# Core non-homologous end joining factors recruit and regulate the activity of MRN at double-strand breaks

**DOI:** 10.64898/2026.11.26.769575

**Authors:** Hannah K. Barnes, Nicolette A. Ender, Samantha T. Refvik, Hana Huskova, Grant Ebel, Jeremy M. Stark, Mauro Modesti, Cara Vaughan, Tanya T. Paull

## Abstract

Endonuclease activity of the DNA double-strand break repair complex MRE11-RAD50-NBS1 (MRN) is stimulated by a protein block on DNA ends, a role that can be fulfilled by the non-homologous end joining (NHEJ) factor DNA-dependent protein kinase (DNA-PK). Here we investigate the functions of core NHEJ components in human cells and show that XRCC4 promotes the rate of MRN association with DNA ends through a phospho-dependent *XRCC4-*NBS1 interaction that is partially competitive with CtIP-NBS1 phospho-interactions. LIG4 loss alters MRN occupancy in a cell-cycle-dependent manner, while catalytically inactive LIG4 induces phospho-DNA-PKcs and MRN accumulation and hyper-resection. In vitro reconstitution of resection shows that XRCC4/LIG4 regulates MRN endonuclease activity and that inactive LIG4 promotes MRN resection in a manner dependent on DNA-PKcs levels. These findings support the idea that the core NHEJ machinery recruits and regulates the activities of MRN, thus coordinating the initiating steps of homologous recombination dynamically with NHEJ outcomes.

## Introduction

DNA double-strand breaks (DSBs) are repaired in mammalian cells primarily through canonical non-homologous end joining (NHEJ) and alternative forms of NHEJ which directly re-ligate ends, or through pathways that depend on replication from an undamaged template (homologous recombination) ^1,2^. The MRE11-RAD50-NBS1 (MRN) complex is critical for homology-directed pathways of repair because of its role as an endonuclease and exonuclease that initiates the resection of the 5 strand. Creation of a gap on the 5 strand at a DSB site, followed by extensive resection by Exo1 and Dna2, generates long 3 single-strand DNA intermediates that are replaced with Rad51 to form the recombinogenic filament that identifies a homologous template and promotes strand exchange^3^. This end resection role of MRN is dependent on its co-factor CtIP, which is regulated by phosphorylation to activate the endonuclease activity of MRE11, the nuclease component of MRN^4–7^.

NHEJ is carried out by a dedicated set of factors that include the heterodimer Ku, DNA-dependent protein kinase catalytic subunit (DNA-PKcs), the coiled-coil bridging factors XRCC4 and XLF, and the NHEJ-specific ligase LIG4, in addition to the accessory factors PAXX, Cyren/MRI, and end processing enzymes^2^. The Ku heterodimer is the DNA end-binding component of DNA-PK, which is present in human cells at micromolar concentrations and is one of the first complexes to recognize DNA ends^8,9^. Cryo-EM studies of the NHEJ machinery as well as single-molecule assays and super-resolution microscopy have elucidated the structure and composition of the long-range synaptic complex (LRSC), which contains DNA-PK holding two DNA ends synapsed but apart, bridged by the core NHEJ factors XRCC4, XLF, and LIG4^10,11^. Rearrangement of this structure and phosphorylation-dependent ejection of DNA-PKcs generates the short-range synaptic complex (SRSC) in which the DNA ends are aligned and one molecule of LIG4 is poised for ligation^12,13^.

The MRN complex requires a protein block for stimulation of its endonuclease activity on DNA ends^4,14,15^, a function that can be fulfilled by heterologous proteins such as streptavidin or by physiologically relevant blocks including Spo11 during meiosis^16,17^. We have previously argued that DNA-PK can act as a functional block and endonuclease stimulator of MRN in human somatic cells, based on in vitro reconstitution of MRN cutting, single-molecule observations of MRN and DNA-PK binding to DNA ends, and cellular assays with DNA breaks induced by restriction enzymes and by Cas9^5,6,18^. In this scenario, DNA-PK bound to DNA ends is recognized by MRN and phosphorylated CtIP which bind at an internal position relative to the DNA-PK complex, promoting endonucleolytic incision^6,14,19^. Use of light-activated Cas9 to examine the early kinetics of MRN association has also confirmed that DNA-PK is located at the DSB with MRN binding internally to this position, consistent with the location of the MRN endonucleolytic incision observed in nuclease assays with recombinant protein in vitro^6^.

These observations are consistent with an important role for DNA-PK in promoting MRN activity through its association with ends; however, DNA-PK does not recognize DNA ends alone but in the context of the other core NHEJ factors including XRCC4, XLF, and LIG4. Here we asked what role if any these factors play in recruiting or activating the MRN complex for initial resection of DSBs and present evidence showing that both XRCC4 and LIG4 regulate MRN recognition and processing of DNA ends in human cells. These observations support the idea that MRN binds to DNA ends *after* formation of the NHEJ long-range complex and that sequential hand-off from NHEJ to homologous recombination is an evolutionarily conserved mechanism to coordinate the major pathways of DSB repair^18^.

## Results

### XRCC4 is required for MRN recruitment and resection at induced DSBs

To investigate the relationship between MRN recruitment to double-strand breaks and the NHEJ machinery at the breaks we performed MRE11 chromatin immunoprecipitation (ChIP) in U2OS osteosarcoma cells expressing the restriction factor AsiSI fused to estrogen receptor (DIvA system)^20^ using lentiviral stable selection. In this system, addition of 4-hydroxytamoxifen (4-OHT) induces nuclear translocation of AsiSI and DSB formation within 4 hrs (Fig. 1A). Here we tested wild-type cells as well as a CRISPR-generated *XRCC4*-deficient U2OS cell line, complemented with either vector only or recombinant wild-type XRCC4 (Fig. 1B), synchronized in G_1_ phase of the cell cycle. As previously shown in this system, addition of 4-OHT induces DSBs at hundreds of AsiSI sites in the genome in wild-type cells (Fig. 1C, example of genome browser view of a representative AsiSI site in Fig. 1D). In contrast, U2OS cells deleted for *XRCC4* exhibit a very low level of MRE11 recruitment, which can be restored by expression of recombinant XRCC4 (Fig. 1C, D). This requirement for XRCC4 was also observed in G_2_ phase cells (Fig. 1E, 1F). Analysis of AsiSI cutting efficiency showed that wild-type and *XRCC4-*deficient cells have equivalent levels of DSB formation (Supp. Fig. 1).

**Figure 1.**
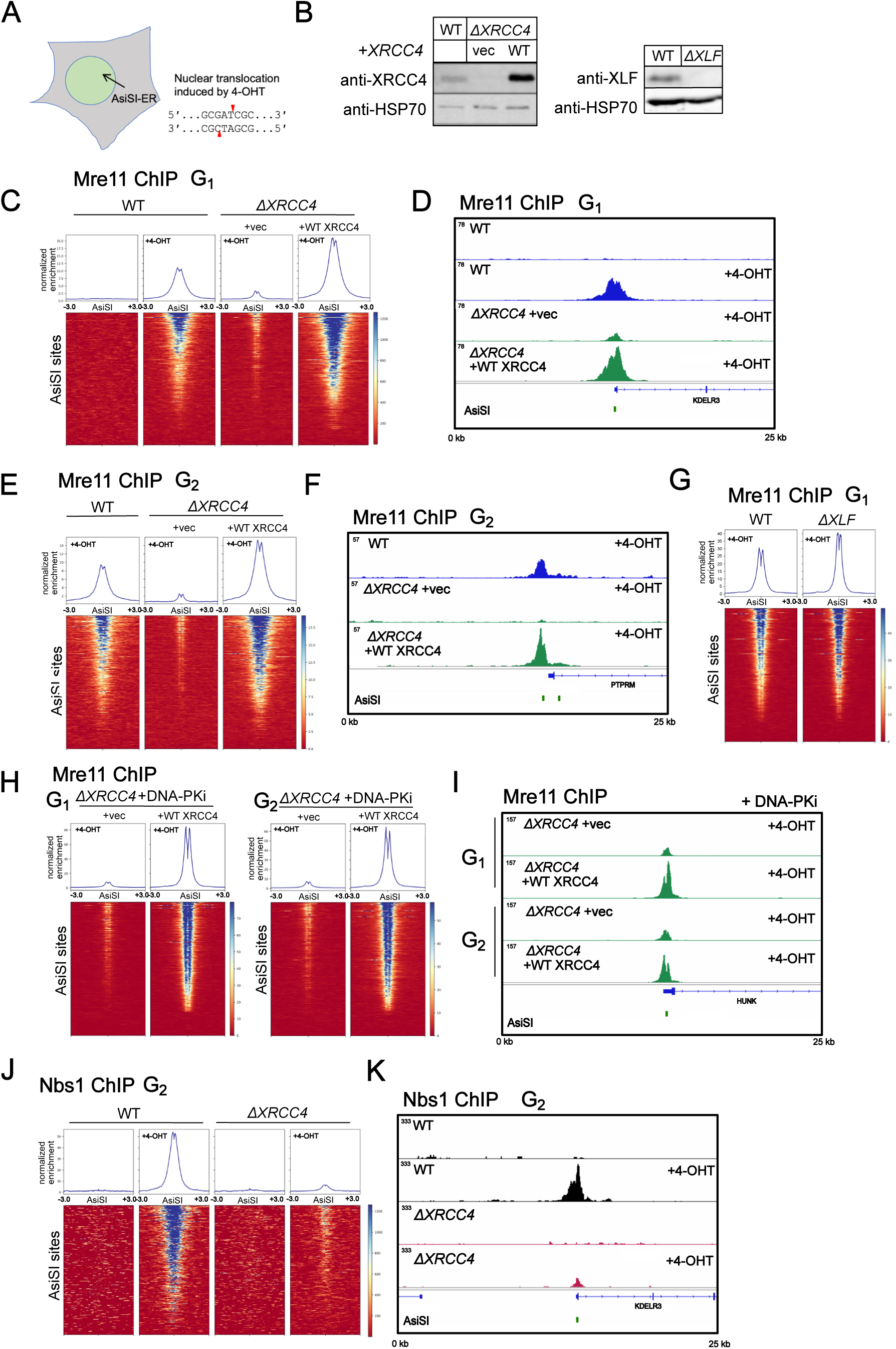
The NHEJ factor XRCC4 promotes MRE11 binding at DSB sites in human U2OS cells. (A) Diagram of the 4-OHT-inducible AsiSI (DIvA) system^20^. (B) Western blot of XRCC4 protein in U2OS wild-type and *XRCC4-*deficient cells, showing complementation with wild-type XRCC4, with HSP70 as a loading control. (C) MRE11 ChIPseq products at the top 300 AsiSI cleavage sites in wild-type (WT) and *XRCC4-*deficient cells synchronized in G_1_, with 4-OHT addition as indicated, showing complementation with wild-type XRCC4. Samples shown are averages of biological duplicates with normalization for input. (D) Genome browser view of MRE11 ChIP accumulation at one AsiSI site (KDELR3) in cell lines shown in (C). (E) MRE11 ChIPseq products as in (C) but synchronized in G_2_. (F) Genome browser view of MRE11 ChIP accumulation at one AsiSI site (PTPRM) in cell lines shown in (E). (G) MRE11 ChIPseq products as in (C) comparing wild-type and *XLF-/-* cells. (H) MRE11 ChIPseq products as in (C) with DNA-PK inhibitor (AZD7648, 1 µM) in G_1_ and in G_2_. (I) Genome browser view of MRE11 ChIP accumulation at one AsiSI site (HUNK) in cell lines shown in (H). with DNA-PK inhibitor. (J) NBS1 ChIPseq products as in (C) in G_2_ synchronized cells. (K) Genome browser view of NBS1 ChIP accumulation at one AsiSI site (KDELR3) in cell lines shown in (J).

We also examined U2OS cells deleted for XLF (Fig. 1B), a binding partner of XRCC4 that contributes to stabilization and bridging of DNA ends during NHEJ^21^. XLF-deficient cells showed similar MRN recruitment as wild-type cells (Fig. 1G), thus the effect we observed seems to be specific to XRCC4. Similarly, we tested the XRCC4 requirement for MRN loading at DSBs in the presence of a catalytic inhibitor of DNA-PK (AZD7648)^22^ which blocks release of DNA-PKcs and eliminates joining of ends through NHEJ. In this experiment, performed in G_1_ and G_2_ phase cells, we found that wild-type recombinant XRCC4 complements *XRCC4*-deficient cells, even in the presence of DNA-PKcs inhibitor (Fig. 1H, genome browser views in Fig. 1I). Thus XRCC4 appears to have a unique role in MRE11 recruitment to breaks that is independent of functional NHEJ or other end joining factors. Lastly, we monitored NBS1 recruitment to AsiSI DSB sites by ChIP and found that *XRCC4-*deficient cells are also deficient in binding of this cofactor of MRE11 (Fig. 1J, K), consistent with the idea that the entire MRN complex fails to associate efficiently with DSBs in the absence of XRCC4.

AsiSI-induced breaks show recruitment of many DSB repair factors, including MRN and XRCC4, based on ChIP experiments monitoring γ-H2AX and other DSB-associated factors^5,20^. We performed ChIP for MRE11 and XRCC4 in wild-type cells after AsiSI induction and monitored the level of each factor at each cut site after scaling for read depth and generation of input-normalized fold enrichment. Analysis of the top 300 most efficiently cut sites shows a strong correlation between MRE11 and XRCC4 binding in G_1_ phase cells, with a Pearson correlation coefficient of 0.91 (Fig. 2A, B). Similar comparisons of MRE11 with LIG4, phospho-DNA-PKcs (S2056) and RPA occupancy after break formation shows that the highest correlation in binding is between MRE11 and RPA, as expected from the critical role of MRE11 in promoting DNA end resection, which produces the single-stranded DNA substrate for RPA binding. Very close to this or even higher in G_2_ phase cells is the correlation between MRE11 and XRCC4 (r=0.87).

**Figure 2.**
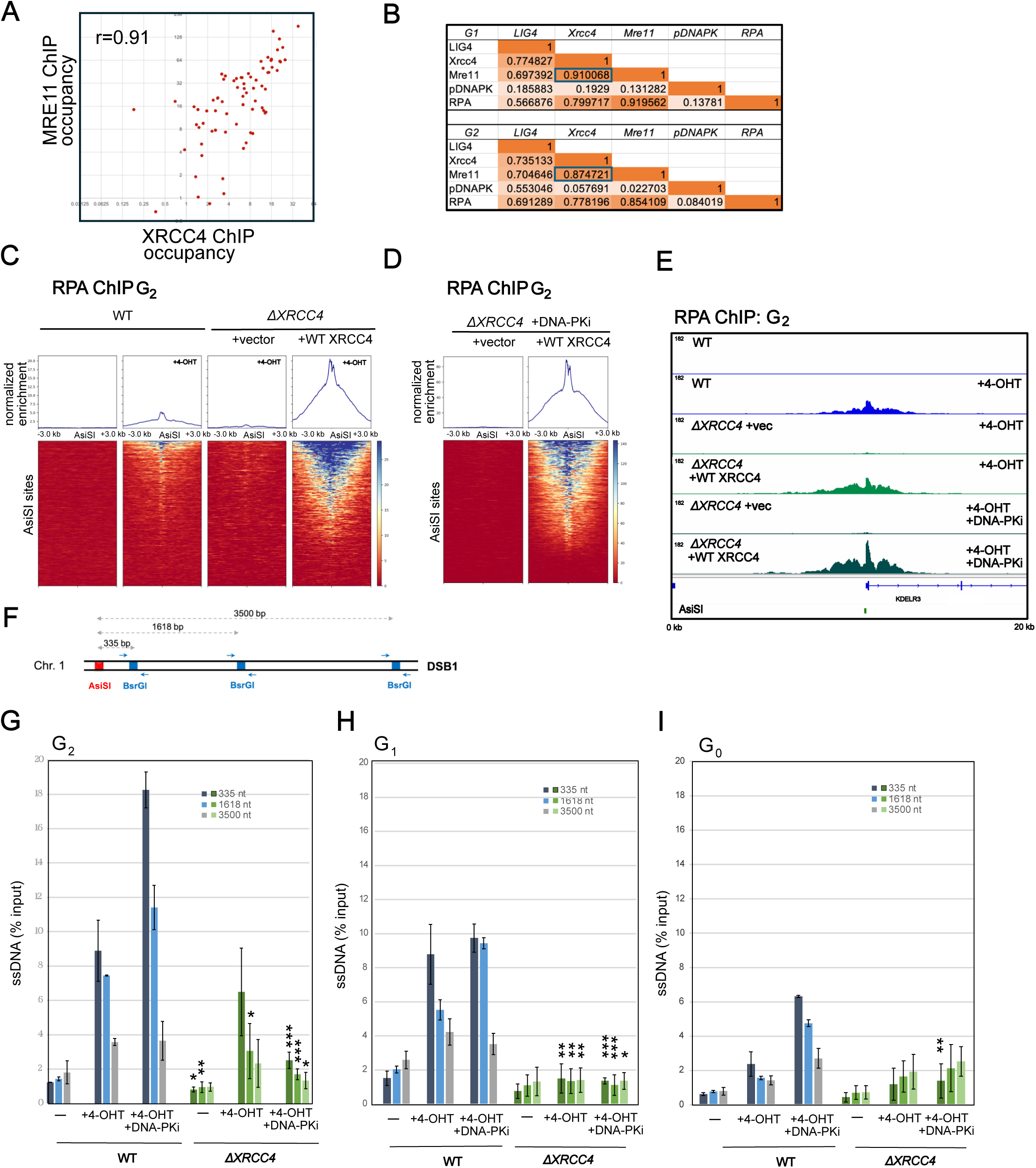
XRCC4 and MRE11 co-localize at DSB sites and promote DSB resection. (A) ChIPseq occupancy of MRE11 and XRCC4 at the top 300 AsiSI genomic cut sites. Overall Pearson’s ρ coefficient is shown. (B) Comparison of correlation coefficients at AsiSI sites comparing LIG4, XRCC4, MRE11, phospho-DNA-PK, and RPA ChIPseq input-normalized samples. (C) RPA ChIPseq products at the top 300 AsiSI cleavage sites in wild-type (WT) and *XRCC4-*deficient cells synchronized in G_2_, with 4-OHT addition as indicated, showing complementation with wild-type XRCC4. (D) RPA ChIPseq products as in (C) comparing *XRCC4-*deficient cells, with or without wild-type XRCC4 expression and DNA-PK inhibitor (AZD7648, 1 µM) in G_2_ cells. (E) Genome browser view of RPA ChIP accumulation at one AsiSI site (KDELR3) in cell lines shown in (C, D). (F) Diagram of qPCR-based system for quantification of DSB resection^120^. Cleavage of genomic DNA by BsrGI, with sites located at various distances from the AsiSI site, is used to distinguish between single-stranded and double-stranded DNA. (G, H, I) Quantitation of resection at an AsiSI site on Chr. 1 is shown in wild-type and *XRCC4-*deficient cells, with or without DNA-PK inhibitor in G_2_, G_1_, or G_0_ cells, respectively. *, **, *** indicates p values < 0.05, 0.01 or 0.005 by 2-tailed Student t test with 2 to 4 biological replicates per test.

Consistent with a role for XRCC4 in MRE11 recruitment, we found that RPA levels at DSB sites in G_2_ phase cells as measured by RPA ChIP are strongly reduced in *XRCC4*-deficient cells compared to wild-type cells (Fig. 2C). Expression of recombinant XRCC4 restores RPA levels at resection intermediates, both in the absence and presence of DNA-PKcs inhibitor (Fig. 2D, browser views in Fig. 2E). Lastly, we measured single-stranded DNA at a representative AsiSI site directly using a qPCR-based method^23^ (Fig. 2F) and found that levels of these intermediates are significantly lower in *XRCC4-*deficient cells in G_0_, G_1_, and G_2_ phase cells, particularly in the presence of DNA-PK inhibition (Fig. 2G-I). These results collectively show that XRCC4 plays a positive role in recruitment of the MRN complex to DSBs as well as the MRN-dependent end processing performed by MRN at these sites.

### Phospho-dependent interactions between XRCC4 and MRE11

In budding yeast the MRE11-RAD50-Xrs2 (MRX) complex is required for NHEJ, in addition to its conserved role in initiating DNA end resection for homologous recombination^24,25^. The Xrs2 protein, an ortholog of NBS1, binds directly to Lif1, the ortholog of XRCC4 in budding yeast^26,27^. These interactions require casein kinase II (CK2) phosphorylation of a site in the C-terminus of XRCC4 (S383), which binds to the FHA domain of Xrs2^28^. Our results with XRCC4 and MRN recruitment to DSB sites in human cells suggested that there may be an analogous interaction between the human factors.

The C-terminus of human XRCC4 contains a large intrinsically disordered region (IDR) that harbors many phosphorylation sites^29^(http://www.phosphosite.org). Phosphorylated T233 in this IDR domain promotes binding of XRCC4 to the DNA damage-related enzymes APLF^30^, PNKP^31^, and APTX^32^ through FHA domain-mediated phospho-peptide recognition^33^. T233 was also shown to be a CK2 target in human cells^31^. We modeled interactions between the XRCC4 C-terminal IDR and the N-terminus of NBS1, which contains a FHA domain adjacent to two BRCT domains, using AlphaFold3 in the context of the known phosphorylation patterns on the IDR (Supp. Table 1). The highest confidence predictions show that two sites on the XRCC4 C-terminal IDR are likely facilitating interactions between XRCC4 and NBS1: phospho-T233 interaction with the FHA domain, and an interaction between phosphorylated S328 and the groove between the BRCT domains (Fig. 3A, B). S328 is a previously identified DNA-PK phosphorylation site^29^ (amino acid numbering according to isoform 1 of human XRCC4, NP071801).

**Figure 3.**
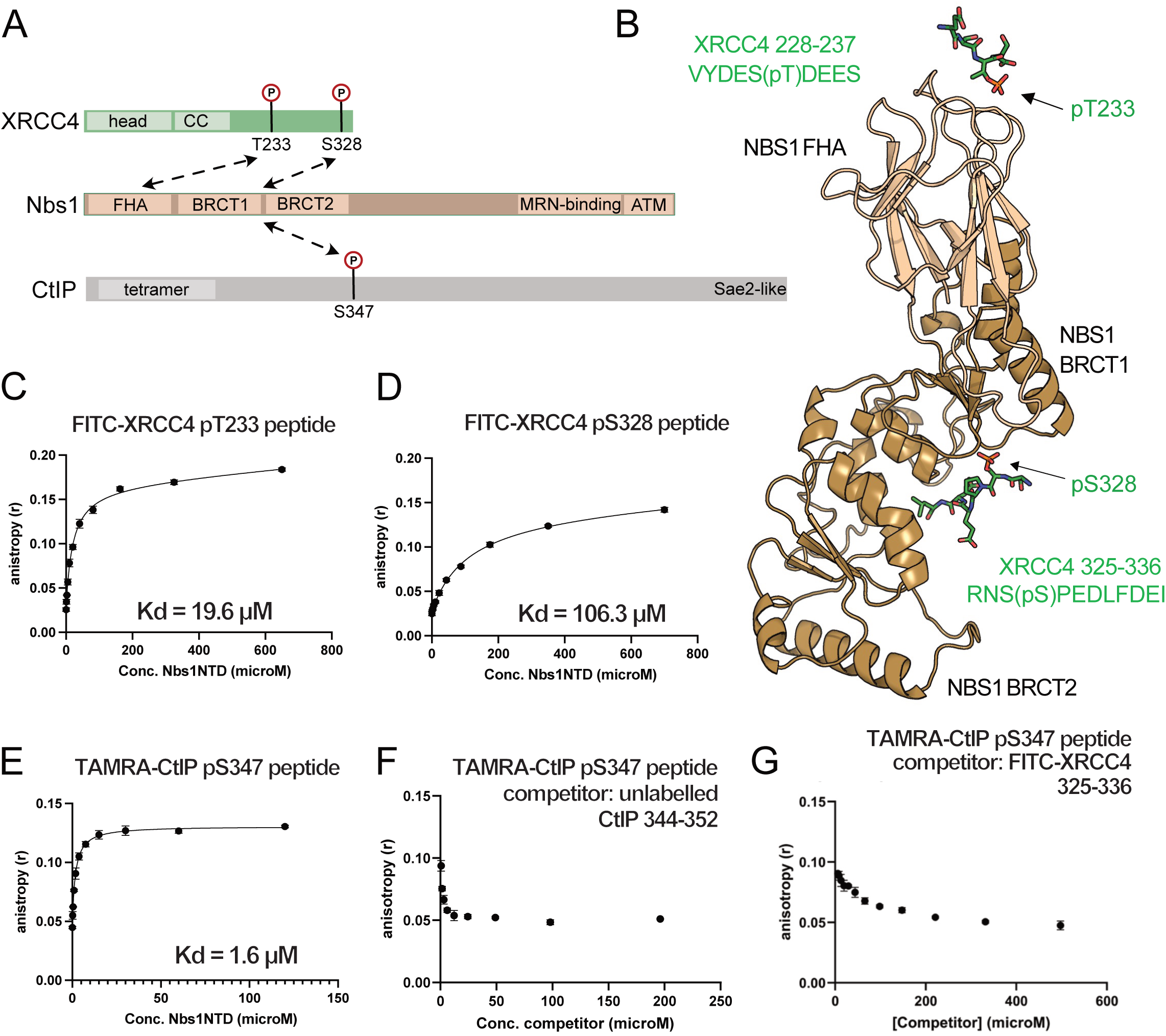
Phosphorylated XRCC4 binds to the N-terminal domains of NBS1. (A) A linear map of XRCC4, NBS1 and CtIP indicating the structural domains, and interactions between phosphorylated residues investigated with fluorescence polarization assays. (B) AlphaFold 3 model of human NBS1 (residues 1-334) bound to the phosphorylated IDR of XRCC4. Only the structured peptides at the phospho-peptide binding sites in the FHA and tandem BRCT domains are shown. The remainder of the IDR is unstructured and not shown. (C) Change in fluorescence anisotropy on addition of phosphorylated XRCC4 residues 228-237 (FITC-VYDES-pT-DEES-NH2) to a titration of indicated concentrations of NBS1 NTD, residues 1-351. (D) As for (C) except with phosphorylated XRCC4 residues 325-336 (FITC-RNS-pS-PEDLFDEI-COOH). (E) As for (C) except with phosphorylated CtIP residues 344-354 (TAMRA-TSL-pS-PSLLQ-NH2). (F) Change in fluorescence anisotropy on competition of 100 nM TAMRA-labelled CtIP phospho-peptide bound to 1.9 µM NBS1 NTD with indicated concentrations of equivalent unlabelled peptide. (G) As (F) but competing TAMRA-labelled CtIP phospho-peptide with FITC.-labelled XRCC4 phospho-peptide (FITC-RNS-pS-PEDLFDEI-COOH)

To test this prediction we measured the affinity of N-terminal FITC-labeled phospho-peptides spanning XRCC4 residues 228-237 and 325-336 with an N-terminal domain (NTD) construct of human NBS1 spanning the FHA and tandem BRCT domains (residues 1-351) using fluorescence polarization (Supp. Table 2). The results confirmed the predicted interactions, with measured dissociation constants of the individually phosphorylated XRCC4 peptides in the low micromolar range (Fig. 3C, D). Previously published isothermal titration calorimetry results have shown that additional phosphorylation of residues proximal to T233 enhance affinity of XRCC4 peptides for the FHA domains of APLF and aprataxin approximately 10-fold^34^, therefore we anticipate that in the context of the full length IDR encompassing both FHA and tandem BRCT interaction sites, and with multiple CK2 and DNA-PK-phosphorylated residues, the affinity will be significantly higher.

These predicted sites of interaction between NBS1 and XRCC4 coincide with previously identified sites for the interaction of other DNA repair proteins with NBS1, including the MRN coactivator, CtIP. While the *S. pombe* homologue of CtIP (Ctp1) has been shown to interact with the FHA domain of NBS1/Xrs2 by crystallography^35,36^, human phospho-peptides of CtIP have been modeled to interact with both the FHA domain and the BRCT1 and 2 domains of hNBS1^37^. The latter interaction is analogous to the interaction of FANCJ with tandem BRCT domains in TOPBP1. Using fluorescence polarization we confirmed that our NBS1 NTD construct interacted with a TAMRA-labeled phospho-peptide spanning CtIP residues 344-352 with a low micromolar dissociation constant (Fig. 3E). This interaction could be competed with an equivalent unlabeled peptide, as expected (Fig. 3F). Titration of the FITC-labelled phospho-XRCC4 peptide, spanning residues 325-336, into a preformed complex between TAMRA-labelled phospho-CtIP and NBS1 NTD also directly competes with the phospho-CtIP peptide, indicating that XRCC4 and CtIP occupy the same site on the tandem BRCT domains of NBS1 (Fig. 3G).

To test for effects of XRCC4 phosphorylation on early stages of MRN recruitment in living cells, we expressed MRE11 tagged with Halo at the C-terminus in wild-type and *XRCC4-*deficient U2OS cells, pretreated with BrdU and then exposed to 405 nm laser damage, monitoring Halo signal in the damage track over the course of 10 min. We examined recruitment in *XRCC4-*deficient cells complemented with either vector only, wild-type full-length XRCC4, XRCC4 lacking the IDR (a.a. 203 to end), or full-length XRCC4 with T233A and S328A mutations (Fig. 4A; C-terminal deletion quantitation in Supp. Fig. 2). MRE11-halo was recruited to the damage site in cells analyzed, but with significantly slower kinetics in the *XRCC4-*deficient cells (green shading indicating significance, p<0.05, 15 cells per line)(Fig. 4B, quantitation in Fig. 4C). Of the XRCC4 alleles expressed, only wild-type XRCC4 increased the level of MRE11 recruitment over the level observed in *XRCC4-*deficient cells, indicating that the C-terminal tail of XRCC4 and specifically T233 and S328 promote recruitment (Fig. 4D).

**Figure 4.**
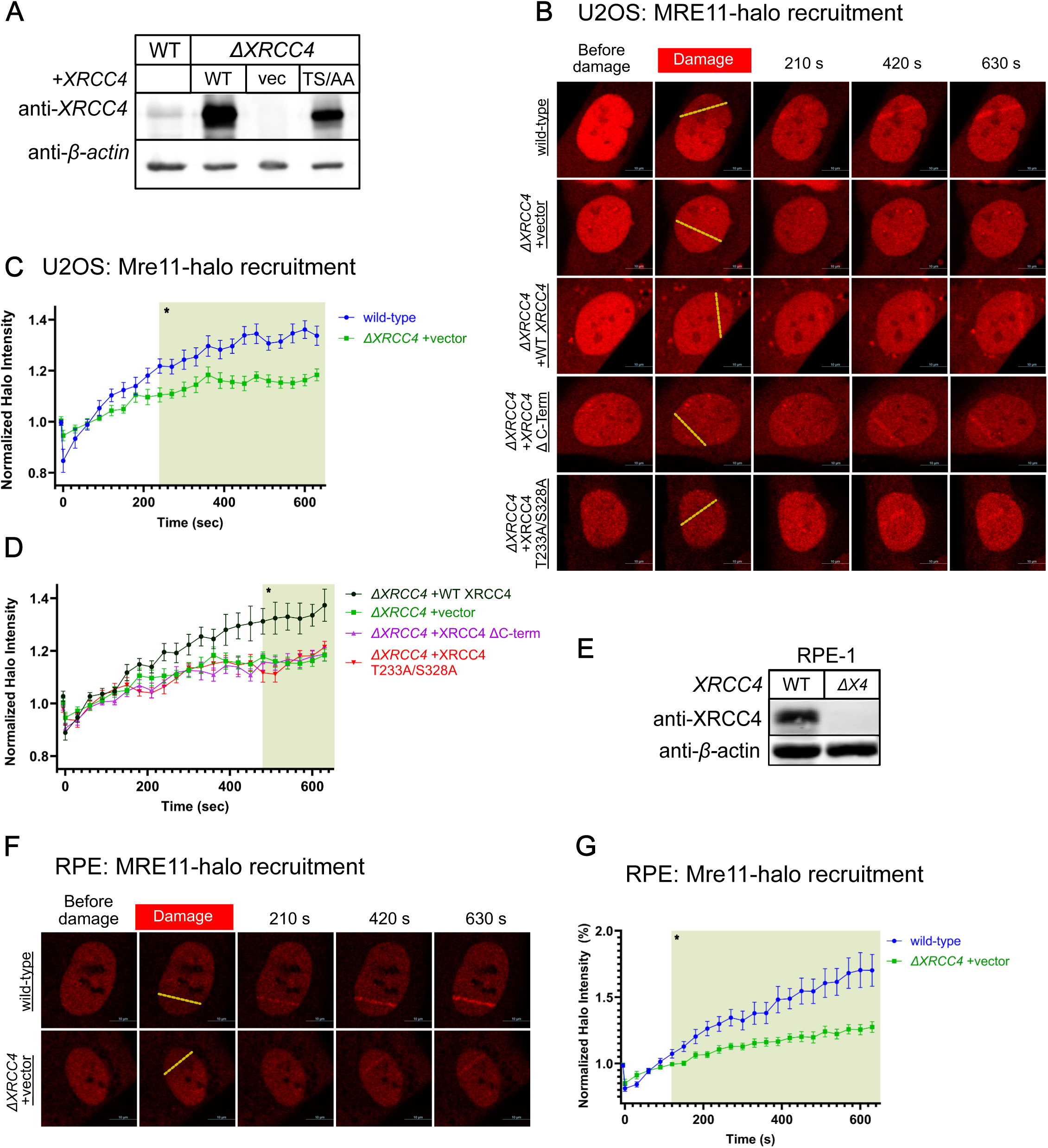
MRE11 recruitment to DNA damage sites is promoted by XRCC4 c-terminal tail phosphorylation. (A) western blot of XRCC4 in wild-type and *XRCC4-*deficient cells with wild-type or T233A/S328A (TS/AA) XRCC4 expression and β-actin as a loading control. (B) Images of live-cell MRE11-halo recruitment to 405 nm laser damage in U2OS cells pre-incubated with BrdU; laser track indicated with yellow line. (C) Quantitation of recruitment of MRE11-halo over time in wild-type and *XRCC4-*deficient cells (15 to 20 cells monitored per line) and with wild-type or XRCC4 mutant allele complementation as indicated. Green shading indicates p values < 0.05 comparing mutant to wild-type values by a two-tailed Welch T-test. (D) Western blot of wild-type and *XRCC4-*deficient RPE-1 cells with β-actin as a blot control. (E) Images of live-cell MRE11-halo recruitment to 405 nm laser damage in RPE-1 cells pre-incubated with BrdU; laser track indicated with yellow line. (F) Quantitation of recruitment of MRE11-halo over time in wild-type and *XRCC4-*deficient cells (15 to 20 cells monitored per line). Green shading indicates p values < 0.05 comparing mutant to wild-type values as in (C).

We also examined MRE11 recruitment in human RPE1 cells, a normal retinal epithelial cell line, for comparison. To do this we generated an *XRCC4-*deficient RPE line via CRISPR Cas9 editing (Fig. 4E) and monitored MRE11-halo recruitment to laser damage. These results show significantly slower MRE11 recruitment during the first 10 minutes after damage, similar to what we observed in U2OS (Fig. 4F, G). However, ChIP-qPCR of MRE11 at 2 representative AsiSI sites in the RPE wild-type and *XRCC4-*deficient lines expressing ER-AsiS1 4 hrs after 4-OHT addition did not show significant differences, in contrast to our results in U2OS (Supp. Fig. 3A). The AsiSI system requires much longer damage exposure compared to the laser system (ChIP samples are harvested after 4 hours of 4-OHT treatment), so we postulate that in RPE cells, while the initial recruitment to damage sites is *XRCC4-*dependent, other mechanisms must exist that promote MRE11 recruitment to DSB sites over longer time periods.

Several recruitment mechanisms have been proposed for MRN at DSBs, including association with MDC1^38–40^, PARP1^41^, Rad17^42^, MRI/Cyren^43^, and various MRN complex post-translational modifications (acetylation^44^ and lactylation^45,46^). We investigated these systematically in RPE-1 cells and found that only lactylation plays a significant role in recruitment of MRN at later time points (4 hrs 4-OHT) in the absence of XRCC4 in this cell type (Supp. Fig. 3B,C). Both MRE11 and NBS1 have been shown to be substrates for lactylation, a modification that is driven by the metabolic intermediate lactate and catalyzed by CBP and Tip60, respectively^45,46^. Blocking glycolysis and thus lactate production with 2-deoxy-D-glucose reduces MRE11 recruitment to AsiSI breaks, specifically in *XRCC4-*deficient cells.

### In-cell binding assay for NBS1-XRCC4 interactions separate from a DSB site

Based on our results with XRCC4 and MRE11 in vitro and at laser-induced and AsiSI-induced damage sites, we propose that a specific phospho-dependent interaction occurs between XRCC4 and NBS1 that promotes MRE11 recruitment. To examine this interaction between MRE11 and XRCC4 in the absence of other DSB-associated factors that could mask their association, we utilized U2OS cells containing a 256-copy Lac operator array integrated into the genome^47^. We inducibly expressed lac repressor in these cells, fused to GFP and the C-terminal IDR tail of XRCC4, as well as the N-terminus of NBS1 fused to a halo domain (Fig. 5A). The GFP-tagged Lac repressor fused to the XRCC4 IDR formed green foci in the nucleus, and over 80% of cells containing a green focus as well as JF549 halo signal (red channel) showed a red focus overlapping with the green focus (Fig. 5B), indicating an interaction between the XRCC4 C-terminal IDR and the N-terminus of NBS1. Expression of halo only failed to generate any red foci, and expression of GFP-lac repressor in the absence of the XRCC4 IDR showed significantly less overlap (25%). We also observed a subset of cells with halo-NBS1 foci that did not overlap with GFP; these were a property of the NBS1 N-terminus since they were not observed with halo only.

**Figure 5.**
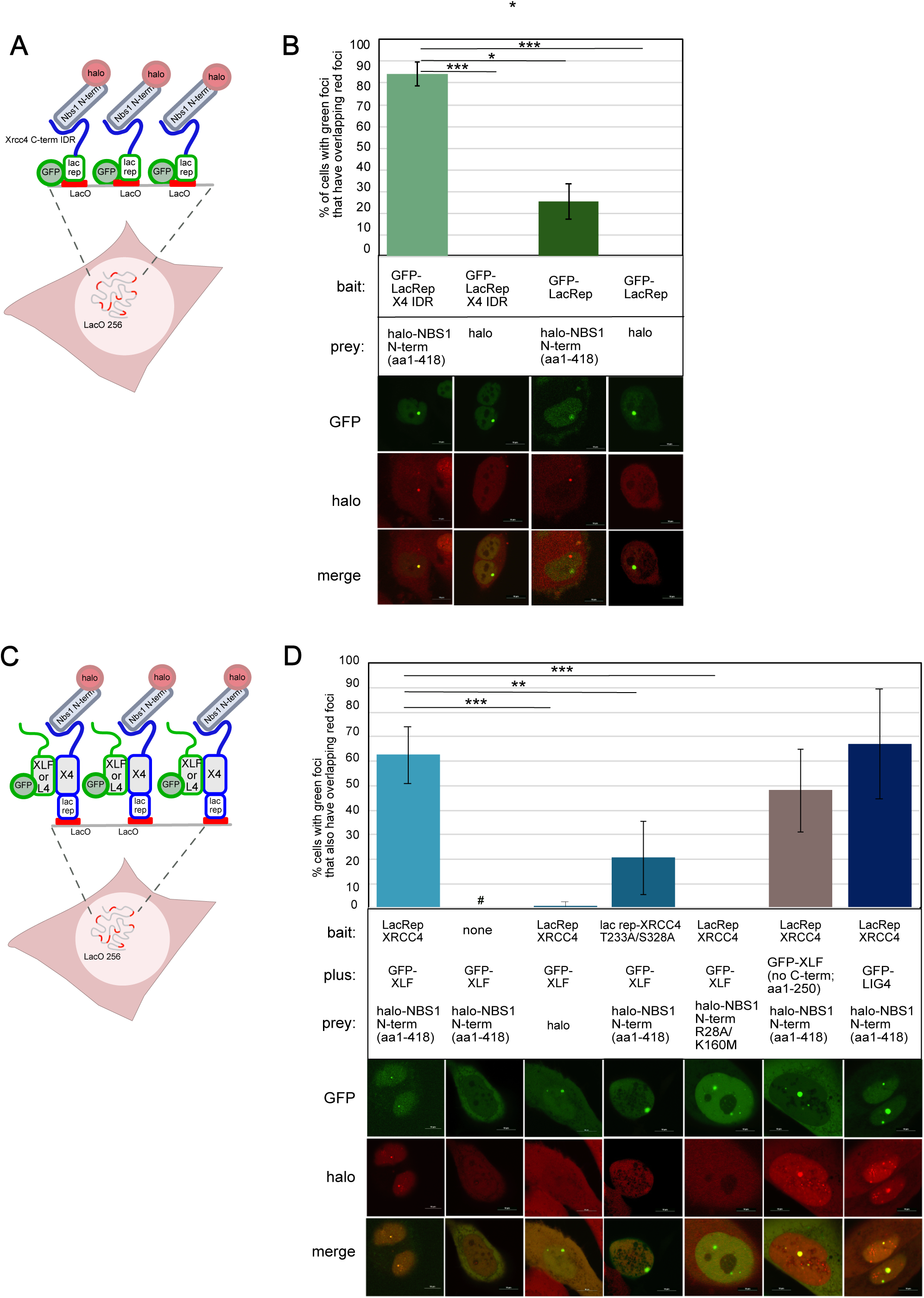
XRCC4 C-terminal tail phosphorylation regulates NBS1 association in human cells. (A) Diagram of 256 LacO array in U2OS cells with GFP-lac repressor-XRCC4 C-terminal IDR (a.a. 203 to 336) expression, as well as the N-terminus of NBS1 containing FHA and BRCT domains (a.a. 1 to 418 with NLS) fused to halo as shown. (B) Quantitation of cells with a green focus (GFP-lac rep-XRCC4 IDR) that also have an overlapping halo (NBS1) focus is shown (>50 cells per replicate, 2 biological replicates per condition). Error bars show standard deviation; *, **, and *** indicate p values < 0.05, 0.01, and 0.005, respectively, by Student t test. Examples of microscopy images for each condition shown below. (C) Diagram of 256 LacO array in U2OS cells with Lac repressor-XRCC4 full-length expression (dark), GFP-LIG4 (or GFP-XLF), as well as the N-terminus of NBS1 containing FHA and BRCT domains (a.a. 1 to 418 with NLS) fused to halo as shown. (D) Quantitation of cells with a green focus (GFP-LIG4 or GFP-XLF) that also have an overlapping halo (NBS1) focus was performed as in (B). # indicates no green foci were observed in the absence of the LacRep-XRCC4 bait.

XRCC4 and XLF together form the scaffold for DNA end bridging within the long-range NHEJ complex, and, like XRCC4, XLF also has an unstructured C-terminal IDR that also contains a Ku-binding motif^48^. To ask whether the C-terminal IDR of XRCC4 can be recognized in the context of XLF, we used the LacO system to visualize the complex by inducibly expressing Lac repressor fused to full-length XRCC4 (no fluorescent tag) simultaneously with GFP-tagged full-length XLF (Fig. 5C). In this configuration we observed GFP foci in the nucleus that were dependent on the lacO array and the Lac repressor-fused XRCC4 protein (Fig. 5D). The FHA-BRCT1-BRCT2 N-terminal domains of NBS1-halo bound to the XRCC4/XLF heterodimer, with more than 60% of cells with GFP foci also showing an overlapping JF549 halo focus, indicating that NBS1-XRCC4 binding can occur in the context of XLF-bound XRCC4. The C-terminal unstructured tail of XLF appears to be dispensable in this case, since a C-terminal truncated form of XLF (a.a. 1 to 250) fused to GFP also shows XRCC4-NBS1 interaction. Mutation of T233 and S328 in Lac repressor-XRCC4 expressed with XLF-GFP shows a significant reduction in NBS1 recruitment, indicating a role for these phosphorylated residues in the XRCC4/XLF complex as well. Reciprocal mutations at the phospho-binding sites within the FHA and tandem BRCT of NBS1 abolish overlapping Halo and GFP signals, further supporting the proposed mechanism for the interaction. Lastly, we replaced GFP-XLF with GFP-LIG4 in cells expressing Lac repressor-XRCC4 and observed both GFP foci as well as overlapping NBS1-Halo signal, thus the C-terminal tail of XRCC4 appears to be necessary and sufficient for MRN interaction and functions in the context of either XLF or LIG4.

### LIG4 and its catalytic activity regulate MRN function in cells and in vitro

LIG4 is the dedicated ligase for NHEJ and is an integral component of long-range synaptic complexes, in both the XLF-dependent conformation as well as the Ku80-mediated domain swap configuration^10,13,49^. To test the effects of LIG4 on MRN-dependent resection we used the DIvA system to perform MRE11 ChIP at AsiSI sites in *LIG4*-deficient U2OS cells compared to wild-type (Fig. 6A, B). These results indicate a slight enhancement of binding of MRE11 to AsiSI DSBs in G_1_ cells, and a slight reduction in G_2_ cells in the absence of *LIG4* (Fig. 6C, D). Changes in RPA occupancy match changes in MRE11 occupancy at these sites (Fig. 6E, F). Inducible expression of recombinant wild-type *LIG4* reversed these cell cycle phase-dependent binding changes in both cases.

**Figure 6.**
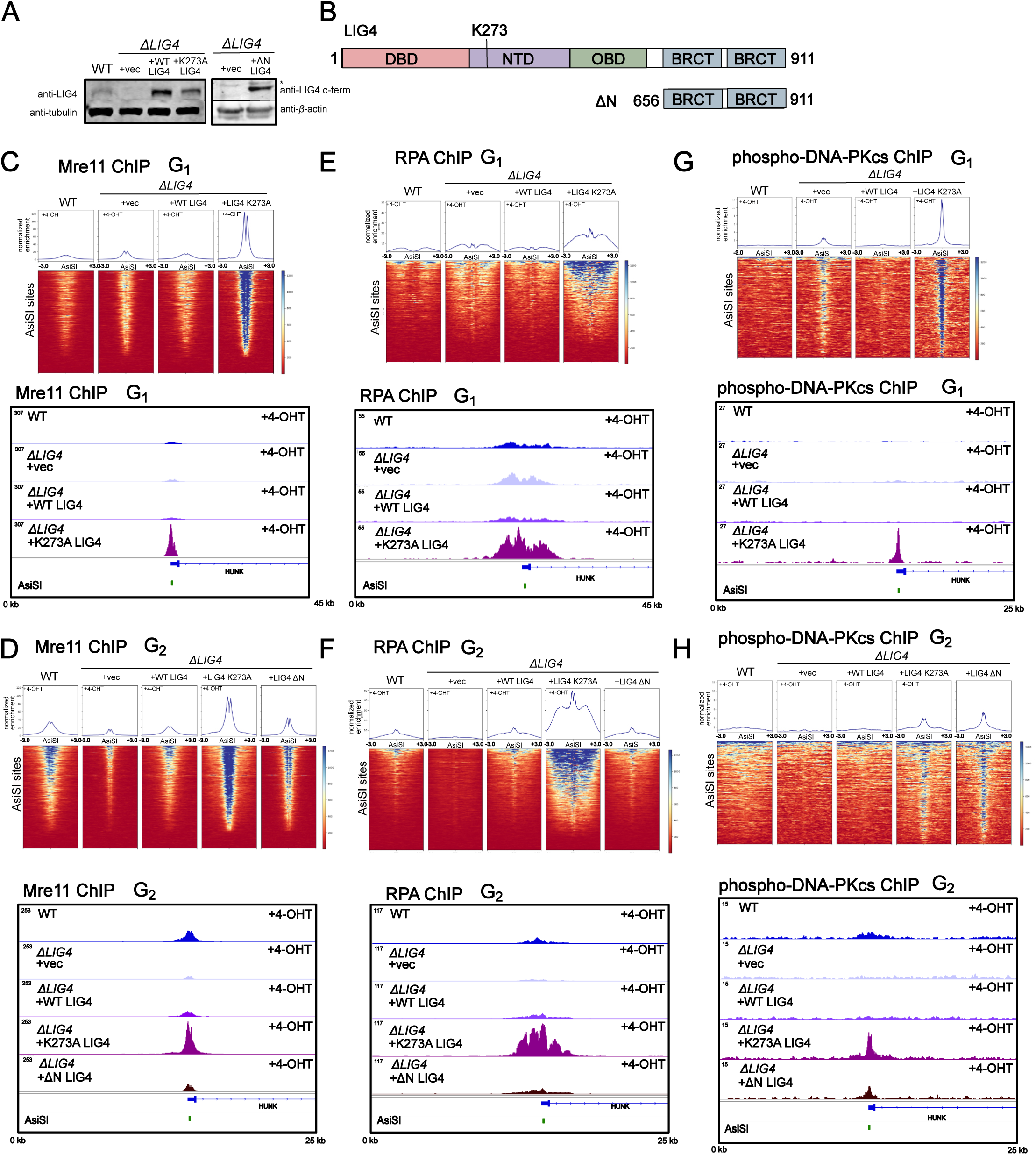
LIG4 regulates MRE11 recruitment and resection in human cells. (A) Western blot of LIG4 in wild-type and *LIG4*-deficient cells complemented with wild-type or K273A LIG4, with tubulin as the loading control. Right panel: the N-terminal deletion mutant of LIG4 was blotted separately using an antibody recognizing the C-terminal BRCT domains of LIG4, with actin as the loading control. (B) Diagram of domains within human LIG4 and the N-terminal deletion mutant (ΔN). (C) MRE11 ChIPseq products at the top 300 AsiSI cleavage sites in wild-type (WT) and *LIG4*-deficient cells synchronized in G_1_, with 4-OHT addition as indicated, showing complementation with wild-type or catalytic mutant K273A LIG4. Samples shown are averages of biological duplicates with normalization for input. Bottom panel: genome browser view of MRE11 ChIP accumulation at one AsiSI site (HUNK). (D) MRE11 ChIPseq products as in (C) but synchronized in G_2_. Complemented cell lines include ΔN LIG4. (E) RPA ChIPseq products at the top 300 AsiSI cleavage sites in wild-type (WT) and *XRCC4-*deficient cells synchronized in G_1_ showing complementation with wild-type or K273A LIG4. Bottom panel: genome browser view of RPA ChIP accumulation at one AsiSI site (HUNK). (F) RPA ChIPseq products as in (F) but in cells synchronized in G_2_. (G) phospho-DNA-PKcs (S2056) ChIPseq products at the top 300 AsiSI cleavage sites in wild-type (WT) and *LIG4*-deficient cells synchronized in G_1_ showing complementation with wild-type or catalytic mutant K273A LIG4. Samples shown are averages of biological duplicates with normalization for input. Bottom panel: genome browser view of pDNA-PKcs ChIP accumulation at one AsiSI site (HUNK). (H) pDNA-PKcs ChIPseq products as in (G) but in cells synchronized in G_2_.

We also examined phospho-DNA-PKcs (S2056) in the *LIG4*-deficient cells and found that G_1_ occupancy changes in parallel with MRE11, with slight accumulation of the kinase in the absence of the LIG4 protein and reduced levels on recombinant expression of LIG4 in the *LIG4*-deficient background (Fig. 6G).

Autophosphorylation by DNA-PKcs is thought to occur rapidly during NHEJ, facilitating access of NHEJ factors to allow modification of the DNA end. This eventually leads to release of the kinase in the transition from the long-range to the short-range synaptic complex which carries out the ligation step of end joining^50–52^. Our ChIP results confirm that this release step is rapid in wild-type cells, when the DSB has ligation-competent, compatible ends, and indicate that in G_1_ cells, loss of LIG4 increases the residence time of phospho-DNA-PKcs. While phospho-DNA-PKcs occupancy tracks MRE11 occupancy and RPA-directed resection in G_1_ on loss of, and re-expression of LIG4, this association is lost in G_2_, where little change of phospho-DNA-PKcs accumulation is seen under any condition (Fig. 6H).

LIG4 also has non-catalytic roles in regulating the recruitment of DNA-PK and XLF to DNA ends as well as promoting autophosphorylation of DNA-PKcs^53–56^. Complementation of *LIG4*-deficient cells with a catalytic mutant of LIG4 (K273A) produced extremely high levels of MRE11 at AsiSI sites genomewide, much higher than in wild-type or uncomplemented cells (Fig. 6C, D). Comparison of resection levels in these cells using RPA ChIP showed that expression of recombinant K273A mutant LIG4 also dramatically increases RPA loading (Fig. 6E, F). These changes are associated with accumulation of phospho-DNA-PKcs (Fig. 6G, H). From these results we conclude that the presence of catalytically inactive LIG4 at DSB sites produces a cell cycle-independent hyper-resection phenotype in comparison to wild-type and *LIG4*-deficient cells and that a higher level of MRE11 recruitment to AsiSI sites is associated with this outcome.

The accumulation of phospho-DNA-PKcs at AsiSI sites is not only observed with K273A LIG4 but also with expression of an N-terminal deletion of LIG4 that leaves only the BRCT domains (ΔN, Fig. 6G, H). However, this deletion mutant does not induce high levels of MRE11 accumulation or hyper-resection (Fig. 6C-F). This result shows that accumulation of DNA-PKcs at a break site is not sufficient for MRN binding and activity and that the N-terminal catalytic and DNA-binding domains of LIG4 also regulate DNA end recognition by MRN.

### LIG4 regulation of MRN endonuclease activity in vitro

We and others have shown that the MRN complex requires a protein block on a DNA end to stimulate endonucleolytic cutting of the 5 strand, which is followed by 3 to 5 exonucleolytic degradation ^6,7,15,19,57,58^. In our in vitro reconstitution of this reaction with human MRN and a 197 nt ^32^P-labeled DNA substrate, we found that DNA-PKcs with Ku forms a very efficient block that promotes MRN cutting in the presence of CtIP and results in a 45 nt product (Fig. 7A).

**Figure 7.**
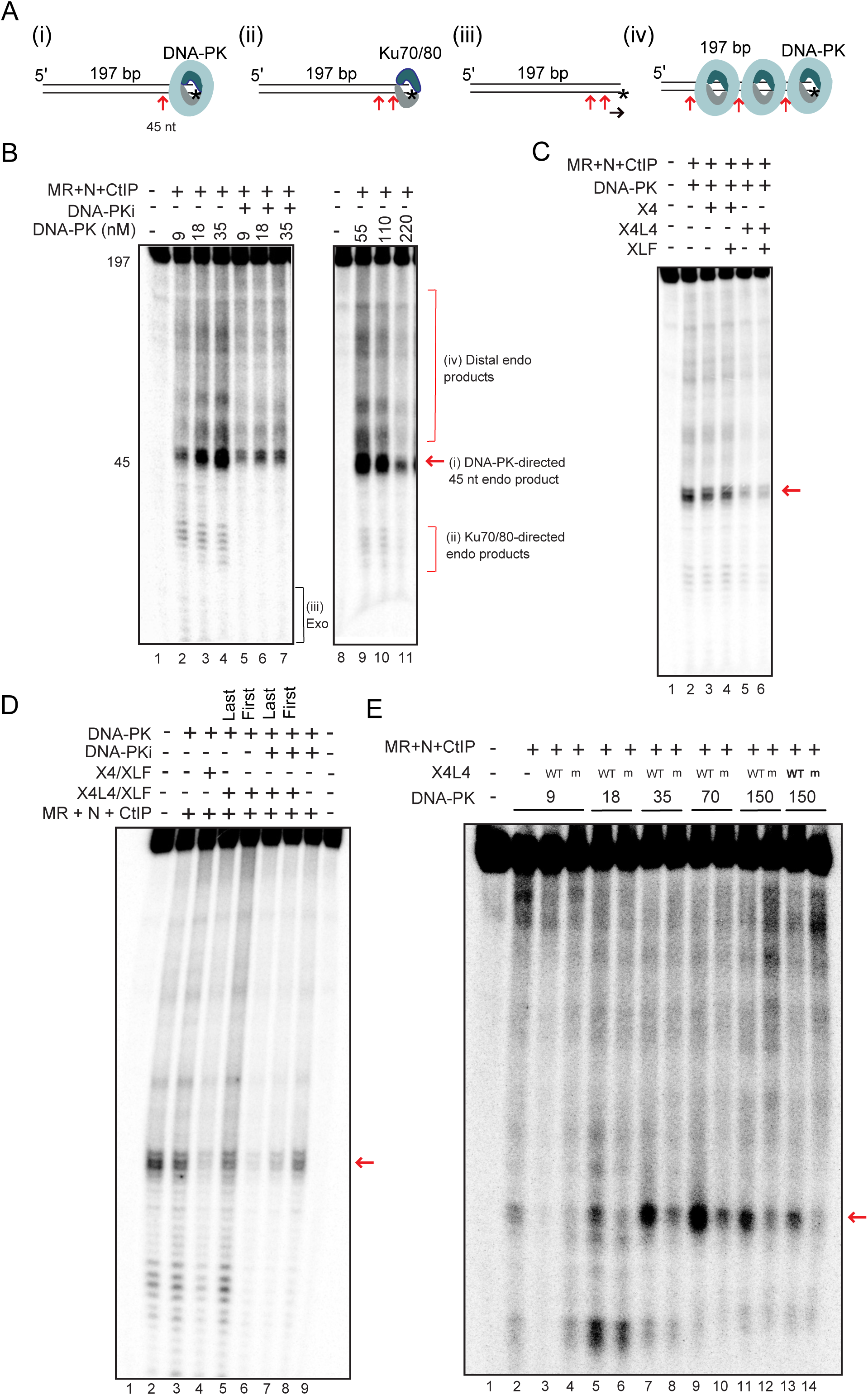
MRN cutting of DNA-PK-bound double-stranded DNA is regulated by XRCC4 and LIG4 in vitro. Representations of possible dsDNA substrates observed in in vitro assays and corresponding sites of endonuclease incision (↑) and exonuclease trimming (→). (i) 45 nt product observed with DNA-PK-bound at the ^32^P-labelled end, (ii) Ku70/80 directed-endonuclease cuts when phospho-DNA-PKcs is dissociated from the DNA end, (iii) exonuclease trimming when DNA-PK has been displaced from the end of the DNA, (iv) excess DNA-PK stacks to allow endonuclease incision distal from the labelled end. (B) Nuclease assays were performed with 35 nM MR, 35 nM NBS1 and 80 nM CtIP in reactions containing less than 35 nM DNA-PK, or 35 nM MR, 70 nM NBS1, 80 nM CtIP in reactions with 55 nM DNA-PK and above. 0.1 mM PFM39 was included in all reactions. (C) Nuclease assays were performed as in (B). X4L4, X4 and XLF were added at 35 nM as indicated and assays carried out without exonuclease inhibitor present. (D) Nuclease assays were performed as in (B) with 70 nM NBS1 and 40 nM XRCC4, XRCC4/LIG4 and XLF as indicated. Either CtIP (first) or XRCC4, XRCC4/LIG4 and XLF (last) were preincubated with DNA-PK, DNA, ATP +/-NU7441 for 30 minutes at room temperature prior to the addition of the remaining components. (E) Nuclease assays were carried out as in (B) but with 25 nM MR and 50 nM NBS1 and CtIP.

Our previously published endonuclease assays were done in the presence of DNA PKi to favor a ‘blocked’ state on the end of the 197nt DNA substrate by preventing DNA-PK autophosphorylation and subsequent dissociation. Since our Alphafold3 model and fluorescence polarization assays suggest that DNA-PK phosphorylated serines are central to NBS1 interactions with XRCC4, we explored whether active DNA-PK influences the outcome of MRN endonuclease cutting in the presence of CtIP. The amount of 45 nt product observed is proportional to the amount of active DNA PK in the assay, but does not change with increasing concentrations of DNA-PK if inhibitor is present (Fig. 7B, lanes 1 to 7). The amount of 45 nt endonuclease product continues to increase as the concentration of DNA-PK exceeds the concentration of MRN but becomes inhibitory at the highest experimentally accessible concentrations (Fig. 7B, lanes 9 to 11). In these conditions higher molecular weight products are observed, consistent with MRN cleaving the DNA further from the 5’ end. 4-6 lower bands are also apparent and these are a consequence of Ku70/80-directed endonuclease activity (Supp. Fig. 4A,B). Exonuclease products are also seen at the smallest molecular weights resolved by the gel.

Addition of XRCC4, alone or in the presence of XLF, to the DNA-PK-bound 197nt substrate complex does not impact endonuclease activity, but addition of the XRCC4*-*LIG4 complex substantially reduces the amount of 45 nt product, independent of XLF (Fig. 7C). The Ku70/80-directed endonuclease activity is not substantially altered by the addition of LIG4. This is independent of phosphorylation by CK2 in XRCC4 but inclusion of DNA-PKi limits the effects of LIG4 on endonuclease activity (Supp. Fig. 4C,D).

These in vitro results are consistent with the effects of the XRCC4*-*LIG4 complex in our G_1_ phase ChIP experiments, where expression of LIG4 in a *LIG4*-deficient line reduces MRE11 localization (MRE11 ChIP) and activity (RPA ChIP) at AsiSI DSBs. Since MRN activity is dominant in G_2_ phase, when CtIP is expressed and phosphorylated by cyclin-dependent kinases, we asked if the normally activating effects of CtIP were being masked by preincubation of the NHEJ factors with DNA-PK in our experimental set up. We attempted to mimic G_2_ conditions in vitro by preincubating CtIP with DNA-PK and DNA, prior to the addition of XRCC4*-*LIG4 and XLF. This order of addition regained the lost MRN endonuclease activity (Fig. 7D, lanes 4 to 5), although to lower levels than observed in the absence of NHEJ components. Inclusion of DNA-PK inhibitor indicated that active DNA-PK is not essential for this effect.

Since titration of DNA-PK in our reconstituted in vitro assay allows us to explore endonuclease cutting both proximal and distal from the 5 end of our 197nt substrate, we investigated the influence of the LIG4 K273A mutant using this approach. Surprisingly, when present at approximately equimolar concentrations with DNA-PK the mutant also inhibits production of the 45 nt endonuclease product (Fig. 7E, lanes 4, 6, 8, 10). However, when DNA-PK is in excess, the previously noted loss of 45nt and Ku-directed endo-products is accompanied by an increase in endonuclease cutting further from the 5 end for the mutant (Fig. 7E, lanes 12, 14). This is consistent with the G_1_ and G_2_ phase observation of enhanced RPA accumulation further from AsiSI DSB in the LIG4 K273A expression in *LIG4*-deficient cells and suggests that the mutant can increase accumulation or stacking of DNA-PK away from the 5 end.

## Discussion

The MRN complex initiates the process of 5 strand resection at DSB sites by making an endonucleolytic incision adjacent to a protein block^4,7,17,19,58,59^. This nicked intermediate is then converted into a gap by MRE11 3 to 5 exonuclease activity, which leads to removal of the block and in some cases into a new DSB through cuts on both strands^58^. We previously demonstrated that DNA-PK bound to DSB ends can function as this critical protein block that promotes MRN endonuclease activity, both in vitro with purified components and in human cells^5,6^. Other arguments in favor of this model are the rapid kinetics of DNA-PKcs binding to DNA ends before the MRN complex^60–62^, the distal location of MRN relative to DNA-PKcs once bound at DNA ends^5,6^, as well as the extremely high levels of DNA-PKcs and Ku70/80 in human cells^8,63–65^. The use of DNA-PKcs as a functional block suggests a sequential model in which NHEJ machinery load onto DNA ends first, followed by MRN and ultimately, a transition to end processing^18^.

Our results here show that XRCC4 and its constitutive partner, LIG4, also play important roles in the recruitment and activity of MRN at DNA ends and further elucidate details of that interaction at both a molecular and cellular level.

### XRCC4 and MRN recruitment

First we demonstrate an interaction between phosphorylated XRCC4 and the N-terminus of NBS1, analogous to the previously demonstrated binding between yeast Lif1 (ortholog of XRCC4) and Xrs2 (ortholog of NBS1)^26,27,66^. Our Alphafold modeling, as well as peptide binding studies and in-cell binding assays, suggest a bidentate interaction between the NBS1 and XRCC4. The NBS1 FHA domain binds a highly acidic stretch of the XRCC4 tail, centered on phosphorylated T233, and the NBS1 tandem BRCT domains bind the extreme C-terminus of XRCC4, including phospho-S328 (isoform 1 numbering), a residue previously shown to be phosphorylated by DNA-PKcs in vitro and in human cells^29,67^. This unstructured region was shown to be phosphorylated on T233 by the ubiquitous kinase CK2, which promotes XRCC4 binding to the DNA end processing enzyme PNKP through its FHA domain^31,68^. A similar interaction was discovered between phosphorylated XRCC4 and the N-terminal FHA domain of the histone chaperone APLF as well as a related FHA domain from the end processing enzyme Aprataxin^34,69,70^.

The N-terminus of NBS1 is a key interaction interface for the MRN complex. The FHA and BRCT domains of NBS1 also recognize CK2-phosphorylated repeated motifs in MDC1 as well as phosphorylated CtIP, the essential cofactor for MRN activity^35,36,38–40^. We confirmed the interaction of a proposed CtIP phospho-peptide surrounding S347 with the NBS1 NTD^37,71^ and found that the interaction can be competed with pS328-containing XRCC4 peptide. This data is consistent with CtIP and XRCC4 sharing one of the phospho-peptide binding sites on NBS1. Our in vitro data suggest this is likely to be the tandem BRCT domain of NBS1 and our findings in cells, in which the interaction is ablated by the K160M mutation, support this conclusion.

XRCC4 alone does not inhibit MRN-CtIP endonuclease activity in our in vitro assays, suggesting that XRCC4 may function to tether MRN proximal to DNA DSBs until its interaction with the NBS1 tandem BRCT domain is competed by the higher affinity interaction with CtIP. Our data do not exclude the possibility that both XRCC4 and CtIP interactions occur simultaneously via the FHA and tandem BRCT domains respectively. The NBS1-interaction site on CtIP is distal from a second known MRN-CtIP binding interface, between pT847 in the Sae2-like domain of CtIP and RAD50, which promotes the cutting state of MR^4,7,72,73^. Our cellular interaction studies indicate that the XRCC4 phosphorylation sites that direct the interaction with NBS1 do not affect complex formation with XLF or LIG4^74^. Together this depicts a system in which multiple phosphorylation sites in the IDRs of XRCC4 and CtIP promote interactions that link NHEJ and MRN complexes.

Using laser damage in live U2OS and RPE-1 cells we found that the C-terminus of XRCC4 promotes the initial recruitment of MRN, but in RPE-1 cells the accumulation of MRN at AsiSI sites at later time points is not impaired in the absence of XRCC4. We hypothesize that this is likely due to alternative mechanisms of MRE11 recruitment that occur over longer time frames. While laser experiments (and other real-time fluorescence measurements) allow observation of the differences in the initial recruitment of MRN, the DIvA system examines later recruitment and long term repair outcomes. Lactylation of MRN components has been suggested as a mechanism promoting MRN complex formation as well as recruitment to DSB sites^45,46^, and we have observed that blocking lactylation through disruption of glycolysis does reduce levels of MRN recruitment, particularly in *XRCC4-*deficient cells. Further work is necessary in a range of cell types to determine how important the lactylation pathway is and how metabolic flux alters the recruitment of MRN to damage sites.

Genetic assays that monitor DNA repair outcomes at long time points after damage are readouts of the cumulative effects of backup pathways and survival mechanisms that act on a lesion and do not necessarily reflect the early molecular events. In *XRCC4*-deficient cells where the initial kinetics of MRN recruitment are impaired, repair events monitored at later time points will reflect a preponderance of homologous recombination because of the fact that NHEJ is completely blocked and MRN-mediated resection still occurs, albeit at a reduced efficiency, over time. Measurement of homologous recombination rates in mammalian cells reflect this relationship and also include the effects of alternative end joining pathways^75–78^.

### LIG4 contributions to MRN activities at DSBs

Our second contribution in this work is the characterization of the role of LIG4 in regulating MRN recruitment and activity at DSB sites. Monitoring MRE11 accumulation by ChIP in DIvA cells shows accumulation at AsiSI sites in G_1_ phase that is increased in the absence of LIG4 (Fig. 6). Our in vitro endonuclease assay mirrors this result, where we observe that the presence of LIG4 reduces the level of MRN endonuclease activity on DNA-PK-bound DNA ends. We speculate that this is a consequence of the reported role of LIG4 in facilitating the transition from the long range synaptic complex (LRSC), in which DNA-PK is bound to the DNA end, to the short range synaptic complex (SRSC) in which pDNA-PKcs has been ejected (Fig. 8). LIG4 is known to have a structural role in promoting formation of the SRSC^11,56,79,80^ as well as stimulating autophosphorylation of DNA-PKcs^53^ which is associated with release of DNA-PKcs from DNA^50,52^. Since DNA-PKcs is a critical component of the end block stimulating MRN, a role of LIG4 in promoting the removal of DNA-PKcs from DNA is consistent with its inhibitory effects on MRN cutting in vitro.

**Figure 8.**
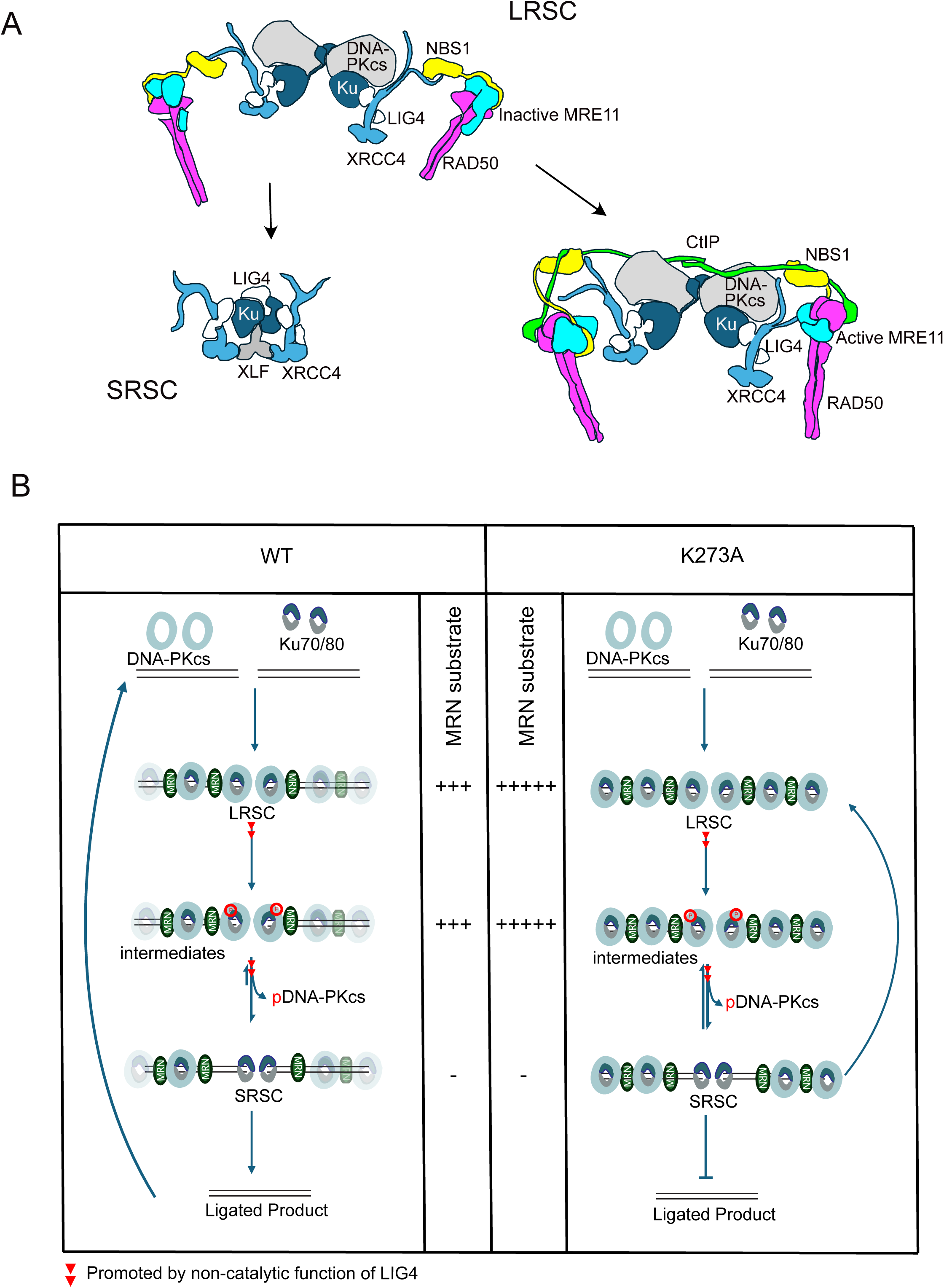
Schematic working models of core NHEJ complexes and MRN on DNA substrates. (A) XRCC4 within the Ku-mediated Long Range Synaptic Complex (LRSC) is the landing pad for NBS1 bound to inactive MRE11 and RAD50. The LIG4 catalytic domain can facilitate displacement of DNA-PKcs and MRN to generate the Short Range Synaptic Complex (SRSC) and the IDR of XRRC4 is available for FHA-domain interactions with end-modifying enzymes. Alternatively phospho-CtIP drives a transition to active MRE11 bound to RAD50 and NBS1. (B) Upon formation of AsiSI DSBs in wild-type (WT) cells, Ku and DNA-PKcs rapidly bind and promote formation of long range synaptic complexes. MRN colocalizes with DNA-PK but MRN endonuclease activity is restricted by the short lifetime of the long range synapse. Autophosphorylation of DNA-PKcs and the non-catalytic function of Ligase 4 promote exposure of the DNA-end for modification. Eviction of phospho-DNA allows formation of the short range synaptic complex which is not compatible with efficient MRN endonuclease activity. AsiSI ends are compatible and are rapidly ligated. The ligated DNA is subject to another round of restriction and ligation as described. In cells with only LIG4 K273A, two changes modify the repair cycle compared to WT cells. Ligation cannot occur (the mutant is ligase-dead) therefore the cycle returns to the long range synapse for a second attempt at repair. Also the lifetime of the short range synaptic complex is shorter than in WT cells so long range complexes are sampled more frequently at any given DSB giving more opportunities for MRN to cut. In addition, MRN and DNA-PK accumulate further from the DSB in LIG4 K273A cells than in LIG4 WT cells through an unknown mechanism, allowing more endonuclease activity distal from the DSB.

Unexpectedly, our ChIP results suggest LIG4’s antagonistic influence on MRE11 is reversed in G_2_, in that LIG4-deficient cells show lower levels of MRE11 recruitment. Our in vitro data showing that preincubation of CtIP with DNA-PK mutes the inhibitory effects of LIG4 may partially explain this result and suggests that the presence of activated CtIP as well as other factors with cell-cycle dependent phosphorylation may drive this change through an unknown mechanism.

### Inactive LIG4 reveals a decision point in DNA end processing

Our ChIP results also show a remarkably high accumulation of MRE11 at AsiSI sites in LIG4-deficient cells complemented with catalytically inactive LIG4. This occupancy promotes hyper-resection as shown by RPA ChIP, and is accompanied by the appearance of phosphoDNA-PKcs. In DIvA cells, individual AsiSI sites will undergo many rounds of AsiSI-induced DSBs, including formation of the LRSC, transition to the SRSC, and LIG4-mediated ligation during the time course of the experiment (4 hrs). AsiSI cutting results in 2 nt 3 cohesive ends, therefore for wild-type cells in G_1_ the rate of this cycle will be relatively fast, at least compared to a scenario where ends need processing before ligation (Fig. 8B). Single-molecule studies show that the lifetime of the LRSC is short relative to the lifetime of the SRSC^11^, therefore while MRN can be recruited to the DSB throughout the cycle via its interaction with XRCC4, the time frame in which an endonuclease-active complex can form is restricted by the requirement that DNA-PK and phospho-CtIP must be bound simultaneously. This is evidenced in wild-type cells by low accumulation of phospho-DNAPKcs and MRE11 ChIP signal in G_1_ and an increase in both MRE11 and RPA accumulation in G_2_ when CtIP is expressed and phosphorylated by Cyclin Dependent Kinases.

In cells in which the LIG4 ligase-dead mutant is expressed, this rapid cycling cannot occur and the AsiSI-induced DSB can happen only once at each accessible AsiSI site (excluding conditions in which alternative ligases substitute for LIG4^55,56,81^). We postulate that failure of ligation in the SRSC directs the cell to initiate another attempt to repair the lesion. In this scenario, high accumulation of phospho-DNA PKcs, MRE11, and RPA at AsiSI sites could be a consequence of mutant LIG4 inducing an increase in the lifetime of the LRSC which would give MRN more opportunity to reach an endonuclease-competent state. However, single molecule fluorescence studies have shown that neither the rate of formation nor the lifetime of the LRSC is dependent on LIG4 or its catalytic activity^11,82,83^.

Alternatively, more frequent sampling of the LRSC, either because of a decrease in the lifetime of the SRSC or an increase in the rate of transition between synaptic states, could also result in an increase in accumulation of MRN. Single molecule fluorescence studies of LIG4 mutant K273R indicate that while the catalytically inactive ligase does form a SRSC, it is structurally altered (with reduced maximal FRET), forms more quickly, and has a reduced lifetime compared with the wild-type SRSC^11,79^. In this case we hypothesize that the dissociating SRSC could cycle rapidly back to a form of the LRSC (Fig. 8B model), such that more long-range complexes would exist at steady state in the population and would result in higher overall levels of MRN binding and recruitment. These results are consistent with our observations in vitro as well as in the ChIP assay in cells.

We also observed in both the DIvA cells as well as the in vitro assay that there is evidence of MRN cutting relatively far (hundreds of nt) from the break site. This is only seen with high levels of DNA-PKcs in the vitro assay and is promoted more efficiently by the K273A mutant LIG4 protein. Current structural models do not account for this but we speculate that there is a LIG4-induced conformational change in DNA-PKcs that prevents stacking (or some form of multimeric associations as previously proposed^84^) on the DNA at internal sites and that the mutant LIG4 is impaired in blocking these conformations. We do not know if this stacking of DNA-PKcs is a consequence of an altered SRSC that returns to the LRSC after failure to ligate, or whether this accumulation of DNA-PKcs is an attribute of normal NHEJ events. Our previous observations of pDNA-PKcs ChIP in DIvA cells showed extended occupancy at distal sites from the break that occurs under normal wild-type conditions and is completely blocked by catalytic inhibitors of DNA-PKcs^6^, consistent with the idea that these conformations are part of the normal behavior of DNA-PKcs as it exists at micromolar levels in human cells.

Based on all of the available evidence we conclude that more frequent sampling of the LRSC is likely occurring in cells expressing the catalytic mutant LIG4 due to a reduced stability and lifetime of the SRSC and that this promotes the higher levels of MRN recruitment and activity at DSB sites due to the presence of DNA-PKcs in the LRSC.

Our observation that the ΔN LIG4 mutant shows high levels of phospho-DNA-PKcs in DIvA cells similar to what is observed with full-length K273A LIG4 expression yet does not give rise to hyper-accumulation of MRE11 or RPA (Fig. 6) suggests that the DNA binding and catalytic domains of the mutant ligase are playing an important role in regulating MRN recruitment. Based on this evidence we also propose that LIG4 regulates the occupancy of DNA-PKcs (and thus the occupancy and activity of MRN) at sites distal from the break through a separate mechanism that requires the DNA binding and catalytic domains of LIG4. Further structural studies are likely required to clarify what this role is mechanistically.

### The role of synapsis

Recent analysis of yeast MRX and core NHEJ factors in vitro reported that Nej1/Dnl4/Lif1 reduces the rate of DNA end resection by MRX in situations where the core NHEJ factors are promoting synapsis of ends^83^. This is an attractive strategy since the synapsis of ends should correlate in most cases with successful end joining. We have not directly measured synapsis in this work, although we do find that the presence of XLF, essential for the formation of the XLF-mediated LRSC dimer^10^, does not significantly impact MRN-mediated endonuclease activity in vitro or in cells. We know that our 197 bp DNA fragment is ligated, albeit inefficiently, in an XLF-dependent manner in vitro (Supp. Fig. 4).

Structural analysis of NHEJ complexes has indicated the capacity for multiple types of interactions that promote synapsis in the human system, including the “domain swap” DNA-PK dimer promoted by trans interactions of the C-terminus of Ku80^49,85^ that forms an alternative type of LRSC. This form of dimerized DNA-PKcs has been shown to favor the repair of DNA damage requiring end processing and MRN nuclease activity^85^, thus it is possible that our in vitro assays produce this dimer and promote MRN activity as a result. We do not make any conclusions about synapsis here but suggest the possibility that human NHEJ has evolved to incorporate MRN into the LRSC using different conformations of DNA-PKcs to regulate MRN activity. In this case, synapsis per se may not be a key factor but the conformation of DNA-PKcs at the synapsed end is likely to be critical.

### Conservation of MRN roles intersecting with NHEJ components on many levels

The MRN complex is not essential for classical NHEJ in eukaryotes outside of budding yeast, based on evidence from *S. pombe*, Xenopus extracts, mouse models, and hypomorphic MRE11 mutant cells from human ATLD and NBS1 patients^86–92^. Nevertheless, other reports show that MRE11 depletion or deletion in mammalian cells reduces the efficiency of both classical and alternative end joining^93–95^. This data clearly indicates a role for MRN in promoting microhomology-based end joining that is accompanied by small deletions at the junctions, but also suggests that MRN has functions in classical NHEJ. This issue remains challenging to address considering that a complete deletion of MRE11 or even mutation of the nuclease domain is cell-lethal in most types of dividing cells^96–98^, and removal or depletion of MRN also blocks DSB-mediated activation of the ATM kinase that controls a large phosphorylation network during damage exposure^99,100^.

Observations of MRN roles in NHEJ also show *XRCC4-*independent functions^93,94^, suggesting that the NBS1-XRCC4 connection we are highlighting here cannot be the sole physical mechanism underlying MRN involvement in NHEJ. Our previous experiments showed complex formation between MRN, CtIP, and DNA-PK in vitro and indicated that CtIP is an essential component of the association between MRN and DNA-PK^5^, thus there must be multiple interactions between the complexes (see model in Fig. 8A).

Taken together, our results show that human NHEJ core components as well as MRN are recruited in an interdependent way to DSB sites, consistent with their evolutionarily conserved functions in NHEJ and co-evolved binding interfaces (see model in Fig. 8B). NHEJ occurs first, if the ends are compatible and available, leading to rapid dissociation of the repair complexes. Failure to complete end joining alters the distribution, composition, and possibly the conformation of NHEJ core complexes, ultimately increasing the likelihood of MRN binding and resection. Understanding this interdependency of homologous recombination and NHEJ, particularly in human cells which have much higher levels of DNA-PK compared to other mammals, is essential to understanding DNA repair outcomes.

## Methods

### Protein Expression and Purification for in vitro experiments

His-tagged NBS1 NTD (amino-acids 1-351) was expressed using a baculovirus system in Sf9 cells (0.4 liters). Cells were lysed by a dounce homogenizer in Nickel buffer (25 mM Tris pH 8, 5 mM imidazole, 10 mM β-mercapto-ethanol and 10% glycerol) plus 500 mM NaCl with Roche Complete EDTA-free protease inhibitor tablets and Pierce Universal Nuclease. Protein was isolated from clarified lysate using Ni-NTA agarose beads (GoldBio), washed in Nickel buffer with low salt (50 mM NaCl) and eluted with gradient to from 5 to 250 mM imidazole. Fractions were pooled and the salt concentration diluted in Q buffer A (25 mM Tris pH8, 2 mM DTT, 10% glycerol) prior to loading on a 5 mL Q HP column (GE Healthcare). Protein was eluted in Q buffer A with a gradient of NaCl. Protein was concentrated using Vivaspin 10kDa MWCO and eluted from Superdex 75 HR 10/30 equilibrated in SEC buffer (25 mM Tris pH 7.4, 150 mM NaCl, 2 mM DTT) plus 1 mM EDTA. The eluted fractions were pooled and concentrated to 500-760 µM and flash frozen in 50 µL aliquots.

Plasmids encoding MRE11 with a C-terminal FLAG tag (pTP5769) and RAD50 with a C-terminal 6xHistidine tag (pTP5768) were constructed by modifications of pMM1816 and pMM1901 respectively, both gifts from Mauro Modesti. These plasmids were co-transfected in 293F suspension cells in Freestyle media (Invitrogen) and harvested after 72 hours. Cells were lysed in FLAG Buffer (50 mM Tris pH8, 50 mM KCl, 10% glycerol and 20 mM b-mercaptoethanol) with 750 mM NaCl and supplemented with 0.5% Tween 20, Roche Complete EDTA-free protease inhibitor tablets and Pierce Universal Nuclease. The clarified supernatant was bound to anti-DYKDDDDK G1 affinity resin (Genscript), washed extensively with FLAG Buffer with and without 750 mM NaCl followed by a 0.5 M LiCl wash, and re-equilibrated into FLAG buffer before elution with competition with FLAG peptide. The salt concentration of the pooled fractions was reduced by dilution with Buffer A0 (25 mM Tris pH8, 10% glycerol, 2 mM DTT) and the protein purified on 1 mL QFF (GE Healthcare) by a gradient to 500 mM NaCl. The purified protein was diluted as before and the concentrated by step elution from 1 mL S HP column (GE Healthcare) using Buffer A0 and a step to 500 mM NaCl, prior to size exclusion chromatography using a Superose 6 HR10/30 column (GE Healthcare) and Buffer A0 plus 100 mM NaCl. MR-containing fractions were flash frozen in 10 µl aliquots.

FLAG-tagged NBS1 was expressed in Sf21 cells and purified as previously described^14^. A plasmid encoding FLAG-CtIP (pTP5774) was cloned under a CMV promoter in the pMM1816 vector backbone and transfected in 293F suspension cells in Freestyle media. In order to maximize activated phosphorylation of CtIP, okadaic acid (12.5 nM) was added to the culture for four hours prior to harvesting, and 1 mM camptothecin was added for the final hour. The cell pellet was lysed in Buffer A100 (20 mM Tris pH8, 100 mM NaCl, 10% glycerol, 2 mM DTT) with 0.05% Tween 20 and Roche Complete protease and phosphatase inhibitor tablets. Purification proceeded as previously published for insect cell-expressed FLAG-CtIP, using anti-DYKDDDDK G1 affinity resin (Genscript)^101^.

DNA-PKcs was the kind gift of Susan Lees Miller, purified as previously described^102^. Ku70/80 was expressed and purified as previously described^103^.

Purified XRCC4, XRCC4/LIG4 and XLF and plasmids containing these genes were the kind gift of Mauro Modesti.

These proteins were also cloned and/or expressed in house. XRCC4 was cloned from pMM1575 (Mauro Modesti) into pET28b (Novagen) with a His6 tag and a TEV cleavage site at the N-terminus (pTP5697). The protein was expressed in BL21 (DE3) pRIL cells (Agilent) and purified according to the published protocol^104^.

XRCC4/LIG4 (pMM5256) was expressed in BL21 (DE3) pRIL and purified according to a published protocol^105^. The ligase-dead K273A mutant of LIG4 was cloned (pTP6111) with Quik Change mutagenesis of pMM5256. Expression and purification proceeded as for the wild-type protein.

### Fluorescence Polarization

All peptides were synthesized by Biomatik or GenScript with either a TAMRA or FITC label, or no label (see Table 1 for details). Peptide concentrations to be used for binding assays were determined using dilution series without protein. Binding and competition assays were done in triplicate in a final volume of 20 ml in a Corning 384 black flat bottom plate using a TECAN SPARK 10M. Data were analyzed using GraphPad Prism. For competition assays 1.9 µM NBS1 NTD and 100 nM TAMRA-CtIP peptide were incubated with a titration of either unlabeled CtIP peptide or FITC-XRCC4*-*peptide 2. All assays were carried out in NBS1 NTD SEC buffer plus 0.05% Tween 20. The CtIP-XRCC4 competition assay included 0.1 mg/ml BSA (NEB).

### AlphaFold modeling

Human NBS1 (residues 1-334) alone and in complex with the XRCC4 IDR (residues 204-336) was modeled with AlphaFold3^106^. Five XRCC4 phosphorylation sites were selected for incorporation into the IDR based on a NetPhos 3.1^107^ score > 0.5, low throughput experimental validation of CK2 or DNA-PK phosphorylation (PhosphoSitePlus^108^), and high conservation (clustal omega^109^). These were iteratively incorporated into successive rounds of modeling. For each highest ranking AlphaFold3 model, the average local pLDDT scores were calculated for the following peptides: XRCC4 residues 229-234, 254-260, 327-333. If more than one peptide site interacted with NBS1 a total average was also calculated (Supplementary Table 1). Models were assessed by average pLDDT rank. XRCC4 pT233 was assumed to be present since CK2 is constitutively active. Addition of pS328 consistently gave the highest average ΔpLDDTs, therefore the model incorporating pT233 and pS328 was chosen as the representative structure and characterized further in vitro and in vivo.

### Nuclease Assays

In vitro nuclease assays were carried out as described^19^. Unless otherwise indicated, NHEJ complexes were preassembled in 10 µl, containing 10 nM DNA-PKcs and 10 nM Ku 35 nM XRCC4 or XRCC4/LIG4, 35 nM XLF and 0.5 – 0.7 nM ^32^P-labeled 197 bp dsDNA. ATP was added, with or without 0.25 mM NU7441 and 0.1 mM PFM39, and reactions were incubated at room temperature for 15 minutes. A premix containing 35 nM MR, 70 nM NBS1 and 80 nM CtIP was added and the reactions were incubated at 37°C for 1 hour and stopped at 37°C for 15 minutes by addition of 0.2% SDS and 10 mM EDTA. The mixture was lyophilized, resuspended in formamide and run on a urea-formamide polyacrylamide gel at 40 W for 1.5 hours.

### Cell Culture

Human U2OS cells were grown in DMEM (Millipore Sigma) with high glucose, L-glutamine, and sodium pyruvate and 10% fetal bovine serum, with 1X PEN/STREP. Human RPE-1 cells were grown in DMEM/F12 1:1 media (Cytiva HyClone) with 10% fetal bovine serum and 1X PEN/STREP. An *XRCC4-*deficient line was generated using Cas9 expressed from two lenticrispr v2^110^–derived plasmids modified to express mRuby or GFP (pTP5839 and pTP5840, respectively) and containing guide RNAs targeting nt 113 and nt 169 within the *XRCC4* ORF. Transduced cells were sorted for both mRuby and GFP and single-cell clones were selected and screened by western blotting for XRCC4 protein. *XLF*-deficient and *LIG4*-deficient U2OS cells were generated using Cas9 expressed from pSpCas9(BB)-2A-GFP (pX458) which was a gift from Feng Zhang (Addgene #48138). Guides used for this were 5 - GTTGGTTTCAGATCTTCAAC-3 (XLF) and 5 - GTTCAGCACTTGAGCAAAAG-3 (LIG4).

Foci experiments were performed with a U2OS 256 LacO line (gift from Roger Greenberg and Kyle Miller).

Cell cycle synchronization for G_0_ cells was performed by serum starvation for 3 days. For G_1_ phase, serum was added to G_0_ cells and 4-OHT incubation was started after 4 hrs. For G_2_ phase, cells were grown in 2 µg/ml aphidicolin for >16 hrs to block cell cycle progression at the start of S phase. Cells were washed in PBS, then released into no-aphidicolin media for 6 hrs before addition of 4-OHT.

### Expression constructs for mammalian cell experiments

AsiSI-ER was expressed from a stably integrated lentivirus under the control of the EF1-α promoter with puromycin selection (pTP5310). *XRCC4* alleles were expressed without tags from lentiviral constructs under doxycycline (tet-on) control with hygromycin selection (wild-type (pTP5330), S328A/T233A (pTP5923), C-terminal deletion 231X (pTP5550)). For foci experiments, the *XRCC4* C-terminus (a.a. 203 to end) was fused to GFP-lac repressor and constitutively expressed from a lentiviral vector derived from lenticrispr v2^110^ (pTP5791) deleted for Cas9 and gRNA. Variations on this plasmid included GFP-lac repressor only (pTP5779), full-length *XRCC4*-lac repressor without GFP (pTP5836), and S328A/T233A full-length *XRCC4*-lac repressor without GFP (pTP6002). Additional constructs used in the foci experiments included NLS-NBS1-halo expressed under doxycycline (tet-on) control from a derivative of pLenti hygro^111^ (pTP5858), NLS-NBS1-halo with R28A and K160M mutations in NBS1 (pTP6042), and halo only (pTP6000). In experiments with full-length *XRCC4*-lac repressor, GFP was expressed under doxycycline control from a pLenti hygro derivative as an N-terminal fusion with full length XLF (pTP5867) or C-terminal truncated XLF (251X, pTP6066), or as an N-terminal fusion with full-length LIG4 (pTP6069).

### ChIP

Human U2OS cells with inducible AsiSI were grown in 150 mm dishes, with 5×10^6^ cells per dish. When recombinant proteins were expressed, doxycycline (1 µg/ml) was added at the time of plating. The following day, cells were treated with 600 nM 4-OHT for 4 h at 37°C. After 4-OHT treatment, cells were fixed with 1% formaldehyde for 7 min at RT with shaking (120 RPM). Crosslinking was stopped by addition of 125 mM glycine for 15 min, washed twice with cold PBS, harvested, flash frozen in liquid nitrogen and stored at -80°C.

For standard ChIP (MRE11, phospho-DNA-PKcs, NBS1, XRCC4) the formaldehyde fixed cells were thawed at RT for 5 min, resuspended by pipetting in 300 µl cold RIPA buffer (50 mM Tris-HCl pH8.0, 150 mM NaCl, 2 mM EDTA pH8.0, 1% NP-40, 0.5% Sodium Deoxycholate, 0.1% SDS) with 1x protease inhibitors (Pierce #A32955) and incubated on ice for 15 min. The chromatin pellet was isolated by centrifugation at 800xg for 3 min. at 4 °C, resuspended in 2.2 ml RIPA buffer with 1x protease inhibitors and sonicated using a Diagenode Bioruptor (UCD-200 at high power, with cycles of 15 sec followed by 15 sec off for 30 min. Cell lysates were then centrifuged at 800xg for 3 min to remove cell debris. The supernatant was then incubated with antibody (1.6 µg of anti-DNA-PKcs pS2056 (Abcam 124918), 3 µl anti-MRE11 (Novus NB100-142), 3 µl anti-NBS1 (Novus NB100-143SS), or 4 µl anti-XRCC4 (Proteintech 15817-1-AP)) for 16 hrs at 4°C, followed by incubation with 25 µl Protein A/G magnetic beads (Pierce) at RT for 3 h. Beads were then washed sequentially at RT once in low salt wash buffer (0.1% SDS, 1% Triton X-100, 2 mM EDTA, 20 mM Tris-HCl pH 8.0, 150 mM NaCl), once in high salt wash buffer (0.1% SDS, 1% Triton X-100, 2 mM EDTA, 20 mM Tris-HCl pH 8.0, 500 mM NaCl), once in LiCl wash buffer (0.25 M LiCl, 1% NP-40, 1% Sodium Deoxycholate, 1 mM EDTA, 10 mM Tris-HCl pH 8.0). Beads were then resuspended in TE buffer (10 mM Tris pH 8.0, 0.1 mM EDTA) and transferred to a fresh tube and finally eluted with 100 µl elution buffer (1% SDS, 100mM NaHCO_3_). Crosslinks were reverted (65°C for 24 h) and DNA was purified with a Qiagen Nucleotide Clean up kit. For RPA ChIP, 2 µg anti-RPA32 antibody (Abcam ab10359) per IP sample was pre-incubated with the protein A/G beads for 2 hrs at RT, washed with PBS + 0.1 mg/ml BSA, and resuspended in PBS/BSA. Antibody-bead complexes were added to sonicated supernatant and rotated for 16 hrs at 4°C.

### Sequencing library preparation

For ChIP sequencing libraries, the eluted DNA was used to make sequencing libraries using the Ultra II DNA Library Prep Kit for Illumina (NEB) with NEBNext Multiplex dual index primers with 12 amplification cycles and 2 additional AMPure XP clean-up steps at 0.8X. Libraries were sequenced by the UT Genomic Sequencing and Analysis Facility (RRID:SCR_021713) using the NovaSeq 6000 SP or S1 platform with PE150 reads or by Novogene using the NovaSeq X Plus 10B or 25B platform with PE150 reads.

### Processing of sequencing data

Raw data was pre-processed with fastp^112^, mapped with BWA-MEM^113^, duplicates were removed with SAMTools RmDup^114^. For each set of cell lines and treatments, an input sample was also sequenced. Coverage tracks were generated using MACS2 callpeak^115^, and local background was estimated based on input sample reads. ChIP and lambda background bedgraph files from MACS2 callpeak were combined using MACS2 bdgcmp^116^ to generate linear fold enrichment tracks. Finally, bigwig files were analyzed individually for each IP to examine accumulated signal and also as averaged IP files from two biological replicates, generated using DeepTools bigwigaverage^117^ at 2 nt resolution. Signal at the 300 most efficiently cleaved AsiSI sites^20^ (cite – 23) was quantified using deepTools computeMatrix in reference-point mode, and visualized with plotHeatmap and plotProfile.

### Data availability

All sequencing datasets are deposited with the NCBI GEO database.

### Halo-MRE11 Laser Micro-irradiation

U2OS and RPE-1 cells were seeded in glass-bottom petri dishes (35×10mm microwell, Cellvis, D35-10-1-N) and grown in DMEM/10% FBS/1% penicillin-streptomycin media containing 60ug/mL BrdU and 1 ug/mL doxycycline for 72 hours. An hour before micro-irradiation, the DMEM was replaced with Leibovitz L-15 phenol-red free/10% FBS media with 1 ug/mL doxycycline and 200nM Janelia Fluor 549 Halo-ligand (GA1110, Promega). Laser micro-irradiation was performed on an inverted Nikon AXR-NSPARC confocal microscope equipped with a stage-top 5% Co2 and 37°C heated incubator, Plan Apochromat λ D 60x (NA – 1.42; WD – 0.15mm) Oil immersion objective, and 405-nm and 561-nm laser lines. Regions of interest (ROIs) were drawn across halo-positive nuclei using NIS-Elements and stimulated with the 405-nm laser set at 100% power with a 32 µs dwell time. Images were collected 5 seconds before damage and once every 30 seconds following micro-irradiation over a period of 10 minutes for a total of 23 frames. The normalized fluorescence intensity from 15-20 cells were quantified using the Bio-Formats plugin^118^ with ImageJ^119^ and plotted against time (s).

### LacO Foci

Cells were grown for 2 days in doxycycline (1 ug/mL) to induce recombinant proteins, then seeded in 12-well plates at 50 to 70% confluence. Cells were incubated with 200 nM Janelia Fluor® 549 HaloTag® Ligand (Promega, GA1110) in complete media for 60 min prior to imaging. For each well, images of at least 50 randomly selected cells exhibiting both nuclear GFP foci and JF549 signal (foci or diffuse) were acquired at 40x magnification on a Nikon Eclipse Ts2-FL microscope using 470 nm and 560 nm filters. The percentage of cells with JF549 foci colocalizing with nuclear GFP foci was calculated for each well and averaged across 2 to 4 replicates. Statistical comparisons between biological replicates was performed with the Student t test, equal variance.

### qPCR quantitation of AsiSI cutting

Across DSB primers for Ch1 were TP10914 (5 -GGAACTGTTCGGTCCCCTTC-3) and TP10915 (5 -AACCAGACCTACCTCCAGGG-3). Across DSB primers for Ch7 were TP10910 (5 - AGCTACCATGCCTGCCAAAT-3) and TP10911 (5 - TTAGCTGGGTATGGTGGTGC-3). No DSB Reference primers near the DACH1 gene were TP11740 (5 - AGATGGCAGTGGAGGAAATG-3) and TP11741 (5 - TCCTGAACCATATCCACCTAGA-3).

## Acknowledgements

Confocal microscopy was performed at the Microscopy and Flow-Cytometry Facility (RRID:SCR_021756), a core facility within the Center for Biomedical Research Support at The University of Texas at Austin. We acknowledge Miaw-Sheue Tsai for production of NBS1 N-term protein pellets (NIH 5P01CA092584) as well as NIH 1R01GM138548 and R35GM161701 to T.P. and R01CA256989 to J.S. M.M. acknowledges the French National Research Agency for support.

## Notes

### Competing Interest Statement

The authors have declared no competing interest.

## References

1. Scully, R., Panday, A., Elango, R., and Willis, N.A. (2019). DNA double-strand break repair-pathway choice in somatic mammalian cells. Nat Rev Mol Cell Biol 20, 698–714. 10.1038/s41580-019-0152-0.

2. Lieber, M.R. The mechanism of double-strand DNA break repair by the nonhomologous DNA end-joining pathway. Annual review of biochemistry 79, 181–211. 10.1146/annurev.biochem.052308.093131.

3. Symington, L.S. (2016). Mechanism and regulation of DNA end resection in eukaryotes. Crit Rev Biochem Mol Biol 51, 195–212. 10.3109/10409238.2016.1172552.

4. Anand, R., Ranjha, L., Cannavo, E., and Cejka, P. (2016). Phosphorylated CtIP Functions as a Co-factor of the MRE11-RAD50-NBS1 Endonuclease in DNA End Resection. Mol Cell 64, 940–950. 10.1016/j.molcel.2016.10.017.

5. Deshpande, R.A., Myler, L.R., Soniat, M.M., Makharashvili, N., Lee, L., Lees-Miller, S.P., Finkelstein, I.J., and Paull, T.T. (2020). DNA-dependent protein kinase promotes DNA end processing by MRN and CtIP. Sci Adv 6, eaay0922. 10.1126/sciadv.aay0922.

6. Deshpande, R.A., Marin-Gonzalez, A., Barnes, H.K., Woolley, P.R., Ha, T., and Paull, T.T. (2023). Genome-wide analysis of DNA-PK-bound MRN cleavage products supports a sequential model of DSB repair pathway choice. Nat Commun 14, 5759. 10.1038/s41467-023-41544-8.

7. Anand, R., Jasrotia, A., Bundschuh, D., Howard, S.M., Ranjha, L., Stucki, M., and Cejka, P. (2019). NBS1 promotes the endonuclease activity of the MRE11-RAD50 complex by sensing CtIP phosphorylation. EMBO J. 38. 10.15252/embj.2018101005.

8. Finnie, N.J., Gottlieb, T.M., Blunt, T., Jeggo, P.A., and Jackson, S.P. (1995). DNA-dependent protein kinase activity is absent in xrs-6 cells: implications for site-specific recombination and DNA double-strand break repair. Proceedings of the National Academy of Sciences 92, 320–324. 10.1073/pnas.92.1.320.

9. Kochan, J.A., Desclos, E.C.B., Bosch, R., Meister, L., Vriend, L.E.M., van Attikum, H., and Krawczyk, P.M. (2017). Meta-analysis of DNA double-strand break response kinetics. Nucleic Acids Research 45, 12625–12637. 10.1093/nar/gkx1128.

10. Chen, S., Lee, L., Naila, T., Fishbain, S., Wang, A., Tomkinson, A.E., Lees-Miller, S.P., and He, Y. (2021). Structural basis of long-range to short-range synaptic transition in NHEJ. Nature 593, 294–298. 10.1038/s41586-021-03458-7.

11. Graham, T.G.W., Walter, J.C., and Loparo, J.J. (2016). Two-Stage Synapsis of DNA Ends during Non-homologous End Joining. Mol Cell 61, 850–858. 10.1016/j.molcel.2016.02.010.

12. Vogt, A., and He, Y. (2023). Structure and mechanism in non-homologous end joining. DNA Repair (Amst) 130, 103547. 10.1016/j.dnarep.2023.103547.

13. Chen, S., Vogt, A., Lee, L., Naila, T., McKeown, R., Tomkinson, A.E., Lees-Miller, S.P., and He, Y. (2023). Cryo-EM visualization of DNA-PKcs structural intermediates in NHEJ. Sci Adv 9, eadg2838. 10.1126/sciadv.adg2838.

14. Deshpande, R.A., Lee, J.H., Arora, S., and Paull, T.T. (2016). Nbs1 Converts the Human Mre11/Rad50 Nuclease Complex into an Endo/Exonuclease Machine Specific for Protein-DNA Adducts. Mol Cell 64, 593–606. 10.1016/j.molcel.2016.10.010.

15. Reginato, G., Cannavo, E., and Cejka, P. (2017). Physiological protein blocks direct the Mre11-Rad50-Xrs2 and Sae2 nuclease complex to initiate DNA end resection. Genes Dev 31, 2325–2330. 10.1101/gad.308254.117.

16. Neale, M.J., Pan, J., and Keeney, S. (2005). Endonucleolytic processing of covalent protein-linked DNA double-strand breaks. Nature 436, 1053–1057.

17. Garcia, V., Phelps, S.E., Gray, S., and Neale, M.J. (2011). Bidirectional resection of DNA double-strand breaks by Mre11 and Exo1. Nature 479, 241–244. 10.1038/nature10515.

18. Paull, T.T. (2021). Reconsidering pathway choice: a sequential model of mammalian DNA double-strand break pathway decisions. Curr Opin Genet Dev 71, 55–62. 10.1016/j.gde.2021.06.011.

19. Deshpande, R.A., Myler, L.R., Soniat, M.M., Makharashvili, N., Lee, L., Lees-Miller, S.P., Finkelstein, I.J., and Paull, T.T. (2020). DNA-dependent protein kinase promotes DNA end processing by MRN and CtIP. Sci Adv 6, eaay0922. 10.1126/sciadv.aay0922.

20. Iacovoni, J.S., Caron, P., Lassadi, I., Nicolas, E., Massip, L., Trouche, D., and Legube, G. (2010). High-resolution profiling of gammaH2AX around DNA double strand breaks in the mammalian genome. EMBO J 29, 1446–1457. 10.1038/emboj.2010.38.

21. Watanabe, G., and Lieber, M.R. (2023). The flexible and iterative steps within the NHEJ pathway. Prog Biophys Mol Biol 180–181, 105–119. 10.1016/j.pbiomolbio.2023.05.001.

22. Fok, J.H.L., Ramos-Montoya, A., Vazquez-Chantada, M., Wijnhoven, P.W.G., Follia, V., James, N., Farrington, P.M., Karmokar, A., Willis, S.E., Cairns, J., et al. (2019). AZD7648 is a potent and selective DNA-PK inhibitor that enhances radiation, chemotherapy and olaparib activity. Nat Commun 10, 5065. 10.1038/s41467-019-12836-9.

23. Zhou, Y., Caron, P., Legube, G., and Paull, T.T. (2014). Quantitation of DNA double-strand break resection intermediates in human cells. Nucleic acids research 42, e19. 10.1093/nar/gkt1309.

24. Moore, J.K., and Haber, J.E. (1996). Cell cycle and genetic requirements of two pathways of nonhomologous end-joining repair of double-strand breaks in *Saccharomyces cerevisiae*. Mol. Cell. Biol. 16, 2164–2173.

25. Chen, L., Trujillo, K., Ramos, W., Sung, P., and Tomkinson, A.E. (2001). Promotion of Dnl4-catalyzed DNA end-joining by the Rad50/Mre11/Xrs2 and Hdf1/Hdf2 complexes. Mol Cell 8, 1105–15.

26. Palmbos, P.L., Daley, J.M., and Wilson, T.E. (2005). Mutations of the Yku80 C terminus and Xrs2 FHA domain specifically block yeast nonhomologous end joining. Mol Cell Biol 25, 10782–10790. 25/24/10782%20%5Bpii%5D%2010.1128/MCB.25.24.10782-10790.2005.

27. Matsuzaki, K., Shinohara, A., and Shinohara, M. (2008). Forkhead-associated domain of yeast Xrs2, a homolog of human Nbs1, promotes nonhomologous end joining through interaction with a ligase IV partner protein, Lif1. Genetics 179, 213–225. 10.1534/genetics.107.079236.

28. Matsuzaki, K., Terasawa, M., Iwasaki, D., Higashide, M., and Shinohara, M. (2012). Cyclin-dependent kinase-dependent phosphorylation of Lif1 and Sae2 controls imprecise nonhomologous end joining accompanied by double-strand break resection. Genes to cells : devoted to molecular & cellular mechanisms 17, 473–493. 10.1111/j.1365-2443.2012.01602.x.

29. Yu, Y., Wang, W., Ding, Q., Ye, R., Chen, D., Merkle, D., Schriemer, D., Meek, K., and Lees-Miller, S.P. (2003). DNA-PK phosphorylation sites in XRCC4 are not required for survival after radiation or for V(D)J recombination. DNA Repair (Amst) 2, 1239–1252. 10.1016/s1568-7864(03)00143-5.

30. Hammel, M., Yu, Y., Radhakrishnan, S.K., Chokshi, C., Tsai, M.-S., Matsumoto, Y., Kuzdovich, M., Remesh, S.G., Fang, S., Tomkinson, A.E., et al. (2016). An Intrinsically Disordered APLF Links Ku, DNA-PKcs, and XRCC4-DNA Ligase IV in an Extended Flexible Non-homologous End Joining Complex. Journal of Biological Chemistry 291, 26987–27006. 10.1074/jbc.M116.751867.

31. Koch, C.A., Agyei, R., Galicia, S., Metalnikov, P., O’Donnell, P., Starostine, A., Weinfeld, M., and Durocher, D. (2004). Xrcc4 physically links DNA end processing by polynucleotide kinase to DNA ligation by DNA ligase IV. EMBO J 23, 3874–3885. 10.1038/sj.emboj.7600375.

32. London, R.E. (2020). XRCC1 - Strategies for coordinating and assembling a versatile DNA damage response. DNA Repair (Amst) 93, 102917. 10.1016/j.dnarep.2020.102917.

33. Durocher, D., Henckel, J., Fersht, A.R., and Jackson, S.P. (1999). The FHA domain is a modular phosphopeptide recognition motif. Mol Cell 4, 387–394. S1097-2765(00)80340-8%20%5Bpii%5D.

34. Cherry, A.L., Nott, T.J., Kelly, G., Rulten, S.L., Caldecott, K.W., and Smerdon, S.J. (2015). Versatility in phospho-dependent molecular recognition of the XRCC1 and XRCC4 DNA-damage scaffolds by aprataxin-family FHA domains. DNA Repair (Amst) 35, 116–125. 10.1016/j.dnarep.2015.10.002.

35. Lloyd, J., Chapman, J.R., Clapperton, J.A., Haire, L.F., Hartsuiker, E., Li, J., Carr, A.M., Jackson, S.P., and Smerdon, S.J. (2009). A supramodular FHA/BRCT-repeat architecture mediates Nbs1 adaptor function in response to DNA damage. Cell 139, 100–111. 10.1016/j.cell.2009.07.043.

36. Williams, R.S., Dodson, G.E., Limbo, O., Yamada, Y., Williams, J.S., Guenther, G., Classen, S., Glover, J.N.M., Iwasaki, H., Russell, P., et al. (2009). Nbs1 flexibly tethers Ctp1 and Mre11-Rad50 to coordinate DNA double-strand break processing and repair. Cell 139, 87–99. 10.1016/j.cell.2009.07.033.

37. Kim, K., Kirby, T.W., Perera, L., and London, R.E. (2021). Phosphopeptide interactions of the Nbs1 N-terminal FHA-BRCT1/2 domains. Sci Rep 11, 9046. 10.1038/s41598-021-88400-7.

38. Chapman, J.R., and Jackson, S.P. (2008). Phospho-dependent interactions between NBS1 and MDC1 mediate chromatin retention of the MRN complex at sites of DNA damage. EMBO reports 9, 795–801. 10.1038/embor.2008.103.

39. Lukas, C., Melander, F., Stucki, M., Falck, J., Bekker-Jensen, S., Goldberg, M., Lerenthal, Y., Jackson, S.P., Bartek, J., and Lukas, J. (2004). Mdc1 couples DNA double-strand break recognition by Nbs1 with its H2AX-dependent chromatin retention. EMBO J 23, 2674– 2683.

40. Spycher, C., Miller, E.S., Townsend, K., Pavic, L., Morrice, N.A., Janscak, P., Stewart, G.S., and Stucki, M. (2008). Constitutive phosphorylation of MDC1 physically links the MRE11-RAD50-NBS1 complex to damaged chromatin. The Journal of cell biology 181, 227–240. jcb.200709008%20%5Bpii%5D%2010.1083/jcb.200709008.

41. Haince, J.-F., McDonald, D., Rodrigue, A., Déry, U., Masson, J.-Y., Hendzel, M.J., and Poirier, G.G. (2008). PARP1-dependent Kinetics of Recruitment of MRE11 and NBS1 Proteins to Multiple DNA Damage Sites. Journal of Biological Chemistry 283, 1197–1208. 10.1074/jbc.M706734200.

42. Wang, Q., Alexander, P., Goldstein, M., Wakeman, T.P., Sun, T., Feng, J., Lou, Z., Kastan, M.B., and Wang, X.-F. (2014). Rad17 recruits the MRE11-RAD50-NBS1 complex to regulate the cellular response to DNA double-strand breaks. EMBO J.

43. Hung, P.J., Johnson, B., Chen, B.-R., Byrum, A.K., Bredemeyer, A.L., Yewdell, W.T., Johnson, T.E., Lee, B.J., Deivasigamani, S., Hindi, I., et al. (2018). MRI Is a DNA Damage Response Adaptor during Classical Non-homologous End Joining. Mol. Cell 71, 332–342.e8. 10.1016/j.molcel.2018.06.018.

44. Yuan, Z., Zhang, X., Sengupta, N., Lane, W.S., and Seto, E. (2007). SIRT1 regulates the function of the Nijmegen breakage syndrome protein. Mol Cell 27, 149–162. 10.1016/j.molcel.2007.05.029.

45. Chen, Y., Wu, J., Zhai, L., Zhang, T., Yin, H., Gao, H., Zhao, F., Wang, Z., Yang, X., Jin, M., et al. (2024). Metabolic regulation of homologous recombination repair by MRE11 lactylation. Cell 187, 294–311.e21. 10.1016/j.cell.2023.11.022.

46. Chen, H., Li, Y., Li, H., Chen, X., Fu, H., Mao, D., Chen, W., Lan, L., Wang, C., Hu, K., et al. (2024). NBS1 lactylation is required for efficient DNA repair and chemotherapy resistance. Nature 631, 663–669. 10.1038/s41586-024-07620-9.

47. Janicki, S.M., Tsukamoto, T., Salghetti, S.E., Tansey, W.P., Sachidanandam, R., Prasanth, K.V., Ried, T., Shav-Tal, Y., Bertrand, E., Singer, R.H., et al. (2004). From silencing to gene expression: real-time analysis in single cells. Cell 116, 683–698. 10.1016/s0092-8674(04)00171-0.

48. Grundy, G.J., Rulten, S.L., Arribas-Bosacoma, R., Davidson, K., Kozik, Z., Oliver, A.W., Pearl, L.H., and Caldecott, K.W. (2016). The Ku-binding motif is a conserved module for recruitment and stimulation of non-homologous end-joining proteins. Nat Commun 7, 11242. 10.1038/ncomms11242.

49. Chaplin, A.K., Hardwick, S.W., Stavridi, A.K., Buehl, C.J., Goff, N.J., Ropars, V., Liang, S., De Oliveira, T.M., Chirgadze, D.Y., Meek, K., et al. (2021). Cryo-EM of NHEJ supercomplexes provides insights into DNA repair. Mol Cell 81, 3400–3409.e3. 10.1016/j.molcel.2021.07.005.

50. Reddy, Y.V., Ding, Q., Lees-Miller, S.P., Meek, K., and Ramsden, D.A. (2004). Non-homologous end joining requires that the DNA-PK complex undergo an autophosphorylation-dependent rearrangement at DNA ends. J Biol Chem 279, 39408– 39413. 10.1074/jbc.M406432200%20M406432200%20%5Bpii%5D.

51. Ding, Q., Reddy, Y.V., Wang, W., Woods, T., Douglas, P., Ramsden, D.A., Lees-Miller, S.P., and Meek, K. (2003). Autophosphorylation of the catalytic subunit of the DNA-dependent protein kinase is required for efficient end processing during DNA double-strand break repair. Mol Cell Biol 23, 5836–5848.

52. Block, W.D., Yu, Y., Merkle, D., Gifford, J.L., Ding, Q., Meek, K., and Lees-Miller, S.P. (2004). Autophosphorylation-dependent remodeling of the DNA-dependent protein kinase catalytic subunit regulates ligation of DNA ends. Nucleic acids research 32, 4351–4357. 10.1093/nar/gkh761%2032/14/4351%20%5Bpii%5D.

53. Cottarel, J., Frit, P., Bombarde, O., Salles, B., Négrel, A., Bernard, S., Jeggo, P.A., Lieber, M.R., Modesti, M., and Calsou, P. (2013). A noncatalytic function of the ligation complex during nonhomologous end joining. Journal of Cell Biology 200, 173–186. 10.1083/jcb.201203128.

54. Lu, H., Shimazaki, N., Raval, P., Gu, J., Watanabe, G., Schwarz, K., Swanson, P.C., and Lieber, M.R. (2008). A Biochemically Defined System for Coding Joint Formation in V(D)J Recombination. Molecular Cell 31, 485–497. 10.1016/j.molcel.2008.05.029.

55. Medina-Suárez, D., Han, L., O’Reilly, S., Liu, J., Wei, C., Brenière, M., Goff, N.J., Chen, C., Modesti, M., Meek, K., et al. (2025). Lig3-dependent rescue of mouse viability and DNA double-strand break repair by catalytically inactive Lig4. Nucleic Acids Res 53, gkae1216. 10.1093/nar/gkae1216.

56. Goff, N.J., Brenière, M., Buehl, C.J., de Melo, A.J., Huskova, H., Ochi, T., Blundell, T.L., Mao, W., Yu, K., Modesti, M., et al. (2022). Catalytically inactive DNA ligase IV promotes DNA repair in living cells. Nucleic Acids Research 50, 11058–11071. 10.1093/nar/gkac913.

57. Anand, R., Ranjha, L., Cannavo, E., and Cejka, P. (2016). Phosphorylated CtIP Functions as a Co-factor of the MRE11-RAD50-NBS1 Endonuclease in DNA End Resection. Mol Cell 64, 940–950. 10.1016/j.molcel.2016.10.017.

58. Deshpande, R.A., Lee, J.H., Arora, S., and Paull, T.T. (2016). Nbs1 Converts the Human Mre11/Rad50 Nuclease Complex into an Endo/Exonuclease Machine Specific for Protein-DNA Adducts. Mol Cell 64, 593–606. 10.1016/j.molcel.2016.10.010.

59. Niu, H., Chung, W.H., Zhu, Z., Kwon, Y., Zhao, W., Chi, P., Prakash, R., Seong, C., Liu, D., Lu, L., et al. (2010). Mechanism of the ATP-dependent DNA end-resection machinery from Saccharomyces cerevisiae. Nature 467, 108–111. nature09318%20%5Bpii%5D%2010.1038/nature09318.

60. Mari, P.-O., Florea, B.I., Persengiev, S.P., Verkaik, N.S., Bruggenwirth, H.T., Modesti, M., Giglia-Mari, G., Bezstarosti, K., Demmers, J.A.A., Luider, T.M., et al. (2006). Dynamic assembly of end-joining complexes requires interaction between Ku70/80 and XRCC4. Proceedings of the National Academy of Sciences 103, 18597–18602. 10.1073/pnas.0609061103.

61. Uematsu, N., Weterings, E., Yano, K., Morotomi-Yano, K., Jakob, B., Taucher-Scholz, G., Mari, P.-O., van Gent, D.C., Chen, B.P.C., and Chen, D.J. (2007). Autophosphorylation of DNA-PKCS regulates its dynamics at DNA double-strand breaks. J Cell Biol 177, 219–229. 10.1083/jcb.200608077.

62. Mikhova, M., Goff, N.J., Janovič, T., Heyza, J.R., Meek, K., and Schmidt, J.C. (2024). Single-molecule imaging reveals the kinetics of non-homologous end-joining in living cells. Nat Commun 15, 10159. 10.1038/s41467-024-54545-y.

63. Heyza, J.R., Mikhova, M., Bahl, A., Broadbent, D.G., and Schmidt, J.C. (2023). Systematic analysis of the molecular and biophysical properties of key DNA damage response factors. eLife 12, e87086. 10.7554/eLife.87086.

64. Anderson, C.W., and Lees-Miller, S.P. (1992). The nuclear serine/threonine protein kinase DNA-PK. Crit Rev Eukaryot Gene Expr 2, 283–314.

65. Gottlieb, T.M., and Jackson, S.P. (1993). The DNA-dependent protein kinase: requirement for DNA ends and association with Ku antigen. Cell 72, 131–142.

66. Matsuzaki, K., and Shinohara, M. (2018). Casein kinase II phosphorylates the C-terminal region of Lif1 to promote the Lif1-Xrs2 interaction needed for non-homologous end joining. Biochem Biophys Res Commun 501, 1080–1084. 10.1016/j.bbrc.2018.05.111.

67. Zhang, Q., Karnak, D., Tan, M., Lawrence, T.S., Morgan, M.A., and Sun, Y. (2016). FBXW7 Facilitates Nonhomologous End-Joining via K63-Linked Polyubiquitylation of XRCC4. Molecular Cell 61, 419–433. 10.1016/j.molcel.2015.12.010.

68. Bernstein, N.K., Williams, R.S., Rakovszky, M.L., Cui, D., Green, R., Karimi-Busheri, F., Mani, R.S., Galicia, S., Koch, C.A., Cass, C.E., et al. (2005). The Molecular Architecture of the Mammalian DNA Repair Enzyme, Polynucleotide Kinase. Molecular Cell 17, 657–670. 10.1016/j.molcel.2005.02.012.

69. Iles, N., Rulten, S., El-Khamisy, S.F., and Caldecott, K.W. (2007). APLF (C2orf13) is a novel human protein involved in the cellular response to chromosomal DNA strand breaks. Mol Cell Biol 27, 3793–3803. 10.1128/MCB.02269-06.

70. Kanno, S., Kuzuoka, H., Sasao, S., Hong, Z., Lan, L., Nakajima, S., and Yasui, A. (2007). A novel human AP endonuclease with conserved zinc-finger-like motifs involved in DNA strand break responses. EMBO J 26, 2094–2103. 10.1038/sj.emboj.7601663.

71. Wang, H., Shi, L.Z., Wong, C.C.L., Han, X., Hwang, P.Y.-H., Truong, L.N., Zhu, Q., Shao, Z., Chen, D.J., Berns, M.W., et al. (2013). The interaction of CtIP and Nbs1 connects CDK and ATM to regulate HR-mediated double-strand break repair. PLoS Genet 9, e1003277. 10.1371/journal.pgen.1003277.

72. Nicolas, Y., Bret, H., Cannavo, E., Acharya, A., Cejka, P., Borde, V., and Guerois, R. (2024). Molecular insights into the activation of Mre11-Rad50 endonuclease activity by Sae2/CtIP. Molecular Cell 84, 2223–2237.e4. 10.1016/j.molcel.2024.05.019.

73. Zdravković, A., Daley, J.M., Dutta, A., Niwa, T., Murayama, Y., Kanamaru, S., Ito, K., Maki, T., Argunhan, B., Takahashi, M., et al. (2021). A conserved Ctp1/CtIP C-terminal peptide stimulates Mre11 endonuclease activity. Proc. Natl. Acad. Sci. U.S.A. 118, e2016287118. 10.1073/pnas.2016287118.

74. Normanno, D., Négrel, A., de Melo, A.J., Betzi, S., Meek, K., and Modesti, M. (2017). Mutational phospho-mimicry reveals a regulatory role for the XRCC4 and XLF C-terminal tails in modulating DNA bridging during classical non-homologous end joining. Elife 6. 10.7554/eLife.22900.

75. Cisneros-Aguirre, M., Lopezcolorado, F.W., Tsai, L.J., Bhargava, R., and Stark, J.M. (2022). The importance of DNAPKcs for blunt DNA end joining is magnified when XLF is weakened. Nat Commun 13, 3662. 10.1038/s41467-022-31365-6.

76. Delacote, F. (2002). An xrcc4 defect or Wortmannin stimulates homologous recombination specifically induced by double-strand breaks in mammalian cells. Nucleic Acids Research 30, 3454–3463. 10.1093/nar/gkf452.

77. Saintigny, Y., Delacôte, F., Boucher, D., Averbeck, D., and Lopez, B.S. (2007). XRCC4 in G1 suppresses homologous recombination in S/G2, in G1 checkpoint-defective cells. Oncogene 26, 2769–2780. 10.1038/sj.onc.1210075.

78. Schulte-Uentrop, L., El-Awady, R.A., Schliecker, L., Willers, H., and Dahm-Daphi, J. (2008). Distinct roles of XRCC4 and Ku80 in non-homologous end-joining of endonuclease- and ionizing radiation-induced DNA double-strand breaks. Nucleic Acids Research 36, 2561–2569. 10.1093/nar/gkn094.

79. Stinson, B.M., Carney, S.M., Walter, J.C., and Loparo, J.J. (2024). Structural role for DNA Ligase IV in promoting the fidelity of non-homologous end joining. Nat Commun 15, 1250. 10.1038/s41467-024-45553-z.

80. Zhao, B., Watanabe, G., Morten, M.J., Reid, D.A., Rothenberg, E., and Lieber, M.R. (2019). The essential elements for the noncovalent association of two DNA ends during NHEJ synapsis. Nat Commun 10, 3588. 10.1038/s41467-019-11507-z.

81. Masani, S., Han, L., Meek, K., and Yu, K. (2016). Redundant function of DNA ligase 1 and 3 in alternative end-joining during immunoglobulin class switch recombination. Proc. Natl. Acad. Sci. U.S.A. 113, 1261–1266. 10.1073/pnas.1521630113.

82. Wang, J.L., Duboc, C., Wu, Q., Ochi, T., Liang, S., Tsutakawa, S.E., Lees-Miller, S.P., Nadal, M., Tainer, J.A., Blundell, T.L., et al. (2018). Dissection of DNA double-strand-break repair using novel single-molecule forceps. Nat Struct Mol Biol 25, 482–487. 10.1038/s41594-018-0065-1.

83. Braunshier, S., Cannavo, E., Morin, V., Kk, S., Acharya, A., Reginato, G., Morati, F., Ropars, V., Guerois, R., Charbonnier, J.-B., et al. (2026). NHEJ-mediated DNA synapsis and RPA-driven MRX exonuclease balance DNA end resection to control DSB repair. Nat Commun. 10.1038/s41467-026-78670-y.

84. Hardwick, S.W., Stavridi, A.K., Chirgadze, D.Y., De Oliveira, T.M., Charbonnier, J.-B., Ropars, V., Meek, K., Blundell, T.L., and Chaplin, A.K. (2023). Cryo-EM structure of a DNA-PK trimer: higher order oligomerisation in NHEJ. Structure 31, 895–902.e3. 10.1016/j.str.2023.05.013.

85. Buehl, C.J., Goff, N.J., Hardwick, S.W., Gellert, M., Blundell, T.L., Yang, W., Chaplin, A.K., and Meek, K. (2023). Two distinct long-range synaptic complexes promote different aspects of end processing prior to repair of DNA breaks by non-homologous end joining. Mol Cell 83, 698–714.e4. 10.1016/j.molcel.2023.01.012.

86. Taylor, E.M., Cecillon, S.M., Bonis, A., Chapman, J.R., Povirk, L.F., and Lindsay, H.D. (2010). The Mre11/Rad50/Nbs1 complex functions in resection-based DNA end joining in Xenopus laevis. Nucleic Acids Res 38, 441–454. 10.1093/nar/gkp905.

87. Kraakman-van der Zwet, M., Overkamp, W.J., Friedl, A.A., Klein, B., Verhaegh, G.W., Jaspers, N.G., Midro, A.T., Eckardt-Schupp, F., Lohman, P.H., and Zdzienicka, M.Z. (1999). Immortalization and characterization of Nijmegen Breakage syndrome fibroblasts. Mutat Res 434, 17–27. 10.1016/s0921-8777(99)00009-9.

88. Stewart, G.S., Maser, R.S., Stankovic, T., Bressan, D.A., Kaplan, M.I., Jaspers, N.G., Raams, A., Byrd, P.J., Petrini, J.H., and Taylor, A.M. (1999). The DNA double-strand break repair gene *hMre11* is mutated in individuals with an Ataxia-Telangiectasia-like disorder. Cell 99, 577–587.

89. Manolis, K.G., Nimmo, E.R., Hartsuiker, E., Carr, A.M., Jeggo, P.A., and Allshire, R.C. (2001). Novel functional requirements for non-homologous DNA end joining in Schizosaccharomyces pombe. EMBO J 20, 210–21.

90. Theunissen, J.W., Kaplan, M.I., Hunt, P.A., Williams, B.R., Ferguson, D.O., Alt, F.W., and Petrini, J.H. (2003). Checkpoint failure and chromosomal instability without lymphomagenesis in Mre11(ATLD1/ATLD1) mice. Mol Cell 12, 1511–1523.

91. Di Virgilio, M., Ying, C.Y., and Gautier, J. (2009). PIKK-dependent phosphorylation of Mre11 induces MRN complex inactivation by disassembly from chromatin. DNA Repair 8, 1311–1320. 10.1016/j.dnarep.2009.07.006.

92. Bender, C.F., Sikes, M.L., Sullivan, R., Huye, L.E., Le Beau, M.M., Roth, D.B., Mirzoeva, O.K., Oltz, E.M., and Petrini, J.H. (2002). Cancer predisposition and hematopoietic failure in Rad50(S/S) mice. Genes Dev 16, 2237–51.

93. Rass, E., Grabarz, A., Plo, I., Gautier, J., Bertrand, P., and Lopez, B.S. (2009). Role of Mre11 in chromosomal nonhomologous end joining in mammalian cells. Nat Struct Mol Biol 16, 819–824. nsmb.1641%20%5Bpii%5D%2010.1038/nsmb.1641.

94. Xie, A., Kwok, A., and Scully, R. (2009). Role of mammalian Mre11 in classical and alternative nonhomologous end joining. Nat Struct Mol Biol 16, 814–818. 10.1038/nsmb.1640.

95. Dinkelmann, M., Spehalski, E., Stoneham, T., Buis, J., Wu, Y., Sekiguchi, J.M., and Ferguson, D.O. (2009). Multiple functions of MRN in end-joining pathways during isotype class switching. Nat Struct Mol Biol 16, 808–813. 10.1038/nsmb.1639.

96. Buis, J., Wu, Y., Deng, Y., Leddon, J., Westfield, G., Eckersdorff, M., Sekiguchi, J.M., Chang, S., and Ferguson, D.O. (2008). Mre11 nuclease activity has essential roles in DNA repair and genomic stability distinct from ATM activation. Cell 135, 85–96. S0092-8674(08)01023-4%20%5Bpii%5D%2010.1016/j.cell.2008.08.015.

97. Yamaguchi-Iwai, Y., Sonoda, E., Sasaki, M.S., Morrison, C., Haraguchi, T., Hiraoka, Y., Yamashita, Y.M., Yagi, T., Takata, M., Price, C., et al. (1999). Mre11 is essential for the maintenance of chromosomal DNA in vertebrate cells. EMBO J 18, 6619–6629. 10.1093/emboj/18.23.6619.

98. Stracker, T.H., and Petrini, J.H. (2011). The MRE11 complex: starting from the ends. Nature reviews. Molecular cell biology 12, 90–103. nrm3047%20%5Bpii%5D%2010.1038/nrm3047.

99. Uziel, T., Lerenthal, Y., Moyal, L., Andegeko, Y., Mittelman, L., and Shiloh, Y. (2003). Requirement of the MRN complex for ATM activation by DNA damage. EMBO J. 22, 5612– 5621.

100. Lee, J.-H., and Paull, T.T. (2021). Cellular functions of the protein kinase ATM and their relevance to human disease. Nat Rev Mol Cell Biol. 10.1038/s41580-021-00394-2.

101. Makharashvili, N., Tubbs, A.T., Yang, S.H., Wang, H., Barton, O., Zhou, Y., Deshpande, R.A., Lee, J.H., Lobrich, M., Sleckman, B.P., et al. (2014). Catalytic and Noncatalytic Roles of the CtIP Endonuclease in Double-Strand Break End Resection. Mol Cell 54, 1022–1033. 10.1016/j.molcel.2014.04.011.

102. Lee, L., Yu, Y., and Lees-Miller, S.P. (2022). Purification of DNA-Dependent Protein Kinase Catalytic Subunit (DNA-PKcs) from HeLa Cells. Methods Mol Biol 2444, 227–241. 10.1007/978-1-0716-2063-2_14.

103. Myler, L.R., Gallardo, I.F., Soniat, M.M., Deshpande, R.A., Gonzalez, X.B., Kim, Y., Paull, T.T., and Finkelstein, I.J. (2017). Single-Molecule Imaging Reveals How Mre11-Rad50-Nbs1 Initiates DNA Break Repair. Mol Cell 67, 891–898.e4. 10.1016/j.molcel.2017.08.002.

104. Modesti, M., Hesse, J.E., and Gellert, M. (1999). DNA binding of Xrcc4 protein is associated with V(D)J recombination but not with stimulation of DNA ligase IV activity. EMBO J 18, 2008–2018. 10.1093/emboj/18.7.2008.

105. Wu, P.-Y., Frit, P., Meesala, S., Dauvillier, S., Modesti, M., Andres, S.N., Huang, Y., Sekiguchi, J., Calsou, P., Salles, B., et al. (2009). Structural and Functional Interaction between the Human DNA Repair Proteins DNA Ligase IV and XRCC4. Molecular and Cellular Biology 29, 3163–3172. 10.1128/MCB.01895-08.

106. Abramson, J., Adler, J., Dunger, J., Evans, R., Green, T., Pritzel, A., Ronneberger, O., Willmore, L., Ballard, A.J., Bambrick, J., et al. (2024). Accurate structure prediction of biomolecular interactions with AlphaFold 3. Nature 630, 493–500. 10.1038/s41586-024-07487-w.

107. Blom, N., Gammeltoft, S., and Brunak, S. (1999). Sequence and structure-based prediction of eukaryotic protein phosphorylation sites. Journal of Molecular Biology 294, 1351–1362. 10.1006/jmbi.1999.3310.

108. Hornbeck, P.V., Zhang, B., Murray, B., Kornhauser, J.M., Latham, V., and Skrzypek, E. (2015). PhosphoSitePlus, 2014: mutations, PTMs and recalibrations. Nucleic Acids Res 43, D512–520. 10.1093/nar/gku1267.

109. Sievers, F., and Higgins, D.G. (2014). Clustal Omega, accurate alignment of very large numbers of sequences. Methods Mol Biol 1079, 105–116. 10.1007/978-1-62703-646-7_6.

110. Sanjana, N.E., Shalem, O., and Zhang, F. (2014). Improved vectors and genome-wide libraries for CRISPR screening. Nature Methods 11, 783–784. 10.1038/nmeth.3047.

111. Kudo, T., Jeknić, S., Macklin, D.N., Akhter, S., Hughey, J.J., Regot, S., and Covert, M.W. (2018). Live-cell measurements of kinase activity in single cells using translocation reporters. Nat Protoc 13, 155–169. 10.1038/nprot.2017.128.

112. Chen, S., Zhou, Y., Chen, Y., and Gu, J. (2018). fastp: an ultra-fast all-in-one FASTQ preprocessor. Bioinformatics 34, i884–i890. 10.1093/bioinformatics/bty560.

113. Li, H., and Durbin, R. (2010). Fast and accurate long-read alignment with Burrows– Wheeler transform. Bioinformatics 26, 589–595. 10.1093/bioinformatics/btp698.

114. Li, H., Handsaker, B., Wysoker, A., Fennell, T., Ruan, J., Homer, N., Marth, G., Abecasis, G., Durbin, R., and 1000 Genome Project Data Processing Subgroup (2009). The Sequence Alignment/Map format and SAMtools. Bioinformatics 25, 2078–2079. 10.1093/bioinformatics/btp352.

115. Zhang, Y., Liu, T., Meyer, C.A., Eeckhoute, J., Johnson, D.S., Bernstein, B.E., Nusbaum, C., Myers, R.M., Brown, M., Li, W., et al. (2008). Model-based analysis of ChIP-Seq (MACS). Genome Biol. 9, R137. 10.1186/gb-2008-9-9-r137.

116. Feng, J., Liu, T., Qin, B., Zhang, Y., and Liu, X.S. (2012). Identifying ChIP-seq enrichment using MACS. Nat Protoc 7, 1728–1740. 10.1038/nprot.2012.101.

117. Ramírez, F., Ryan, D.P., Grüning, B., Bhardwaj, V., Kilpert, F., Richter, A.S., Heyne, S., Dündar, F., and Manke, T. (2016). deepTools2: a next generation web server for deep-sequencing data analysis. Nucleic Acids Res 44, W160–W165. 10.1093/nar/gkw257.

118. Linkert, M., Rueden, C.T., Allan, C., Burel, J.-M., Moore, W., Patterson, A., Loranger, B., Moore, J., Neves, C., MacDonald, D., et al. (2010). Metadata matters: access to image data in the real world. Journal of Cell Biology 189, 777–782. 10.1083/jcb.201004104.

119. Schneider, C.A., Rasband, W.S., and Eliceiri, K.W. (2012). NIH Image to ImageJ: 25 years of image analysis. Nat Methods 9, 671–675. 10.1038/nmeth.2089.

120. Zhou, Y., and Paull, T.T. (2021). Quantifying DNA End Resection in Human Cells. Methods Mol. Biol. 2153, 59–69. 10.1007/978-1-0716-0644-5_5.

