## Supplementary Figures 1 - 4 for "Core non-homologous end joining factors recruit and regulate the activity of MRN at double-strand breaks"

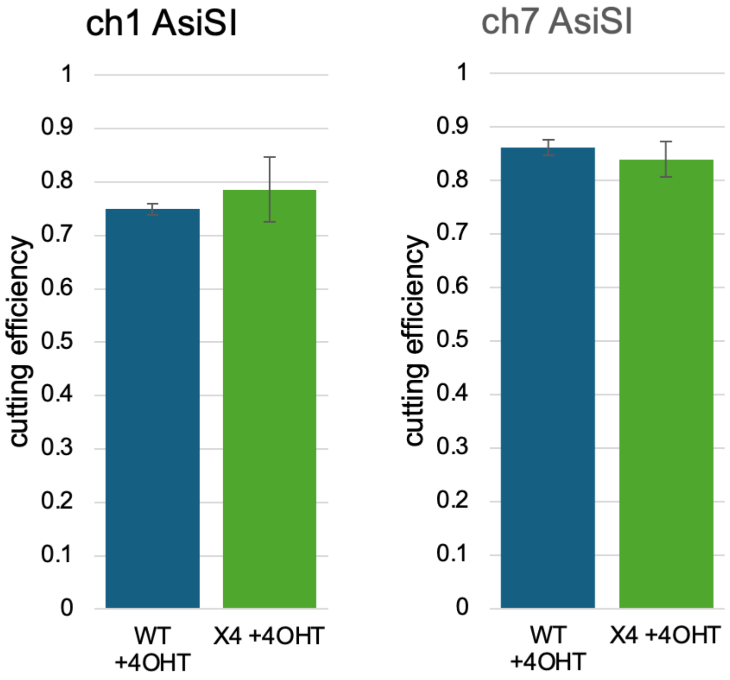


**Supplementary Figure 1. AsiSI cutting efficiency is similar in wild-type and XRCC4-deficient cells.** Input DNA from wild-type and XRCC4-deficient ChIP samples (2 biological replicates for each line) were analyzed for DSB cutting at 2 AsiSI sites after 4-OHT exposure. Amplicons across each AsiSI site were used to monitor cutting, with qPCR at a no-DSB reference locus used as reference genomic DNA control. Error bars indicate standard deviation. Cutting efficiency was calculated using the equation (1-(2^(-deltadeltaCt))) with deltadeltaCt = Across DSB deltaCt - No DSB deltaCt

A

XRCC4 wt

**Q13426 (100%), 38,287.7 Da**
**DNA repair protein XRCC4 OS=Homo sapiens OX=9606 GN=XRCC4 PE=1 SV=2**
**7 exclusive unique peptides, 8 exclusive unique spectra, 12 total spectra, 97/336 amino acids (29% coverage)**

MERKISR**IHL** **VSEPSITHFL** **QVSWEK**TLES GFVITLTDGH SAWTGTVSES EISQEADDMA MEKGKYVGEL RK**ALLSGAGP**
**ADVYTFNFSK** ESCYFFFEKN LKDVSFRLGS FNLEKVENPA EVIRELICYC LDTIAENQAK NEHLQKENER LLRDWNDVQG
RFEKCVSAK**E** **ALETDLYKRF** **ILVLNEK**KTK IRSLHNKLLN AAQEREKDIK QEGETAICSE MTADRDPVYD ESTDEESENQ
TDLSGLASAA VSK**DDSIISS** **LDVTDIAPSR** KRRQRMQRNL GTEPK**MAPQE** **NQLQEK**ENSR PDSSLPETSK K**EHISAENMS**
**LETLR**NSSPE DLFDEI

XRCC4ΔC-term

**Q13426 (100%), 38,287.7 Da**
**DNA repair protein XRCC4 OS=Homo sapiens OX=9606 GN=XRCC4 PE=1 SV=2**
**2 exclusive unique peptides, 2 exclusive unique spectra, 4 total spectra, 26/336 amino acids (8% coverage)**

MERKISRIHL VSEPSITHFL QVSWEKTLES GFVITLTDGH SAWTGTVSES EISQEADDMA MEKGKYVGEL RK**ALLSGAGP**
**ADVYTFNFSK** ESCYFFFEKN LKDVSFRLGS FNLEKVENPA EVIRELICYC LDTIAENQAK NEHLQKENER LLRDWNDVQG
RFEKCVSAKE ALETDLYKR**F** **ILVLNEK**KTK IRSLHNKLLN AAQEREKDIK QEGETAICSE MTADRDPVYD ESTDEESENQ
TDLSGLASAA VSKDDSIISS LDVTDIAPSR KRRQRMQRNL GTEPKMAPQE NQLQEKENSR PDSSLPETSK KEHISAENMS
LETLRNSSPE DLFDEI

B

| | Average Intensity | |
| --- | --- | --- |
| | N-term | C-term |
| XRCC4 wt | 9.14E+06 | 8.19E+06 |
| XRCC4 ΔC-term | 4.41E+06 | 0 |

**Supplementary Figure 2. Quantitation of XRCC4ΔC-terminus mutant by mass spectrometry.** (A) XRCC4 protein sequence coverage maps for XRCC4 wt and XRCC4ΔC-term lysates. (B) Averaged intensities of quantified peptides found within N-terminal region (1-203) and C-terminal region (204-336) of XRCC4 wt and XRCC4 ΔC-term lysates

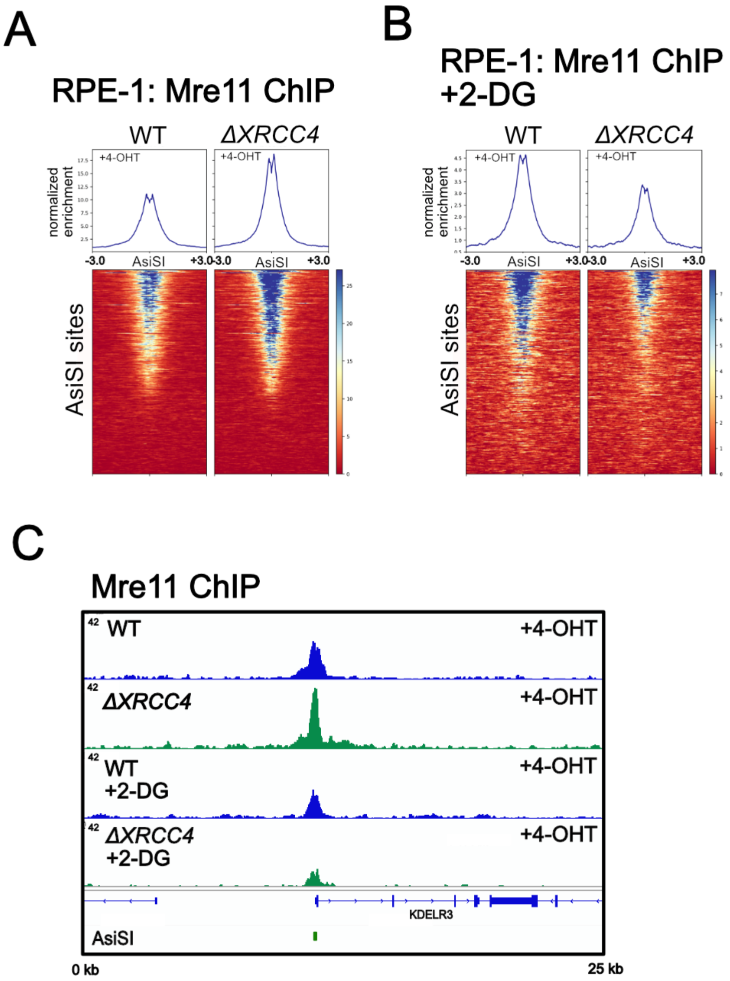


**Supplementary Figure 3. 2-DG treatment reduces levels of Mre11 recruitment to AsiSI breaks in XRCC4-/- cells.** (A, B) Mre11 ChIP was performed as in Fig. 1 in wild-type and XRCC4-/- RPE-1 cells as indicated. (C) Genome browser view of Mre11 ChIP accumulation at one AsiSI site (KDELR3) in cell lines shown in (A,B).

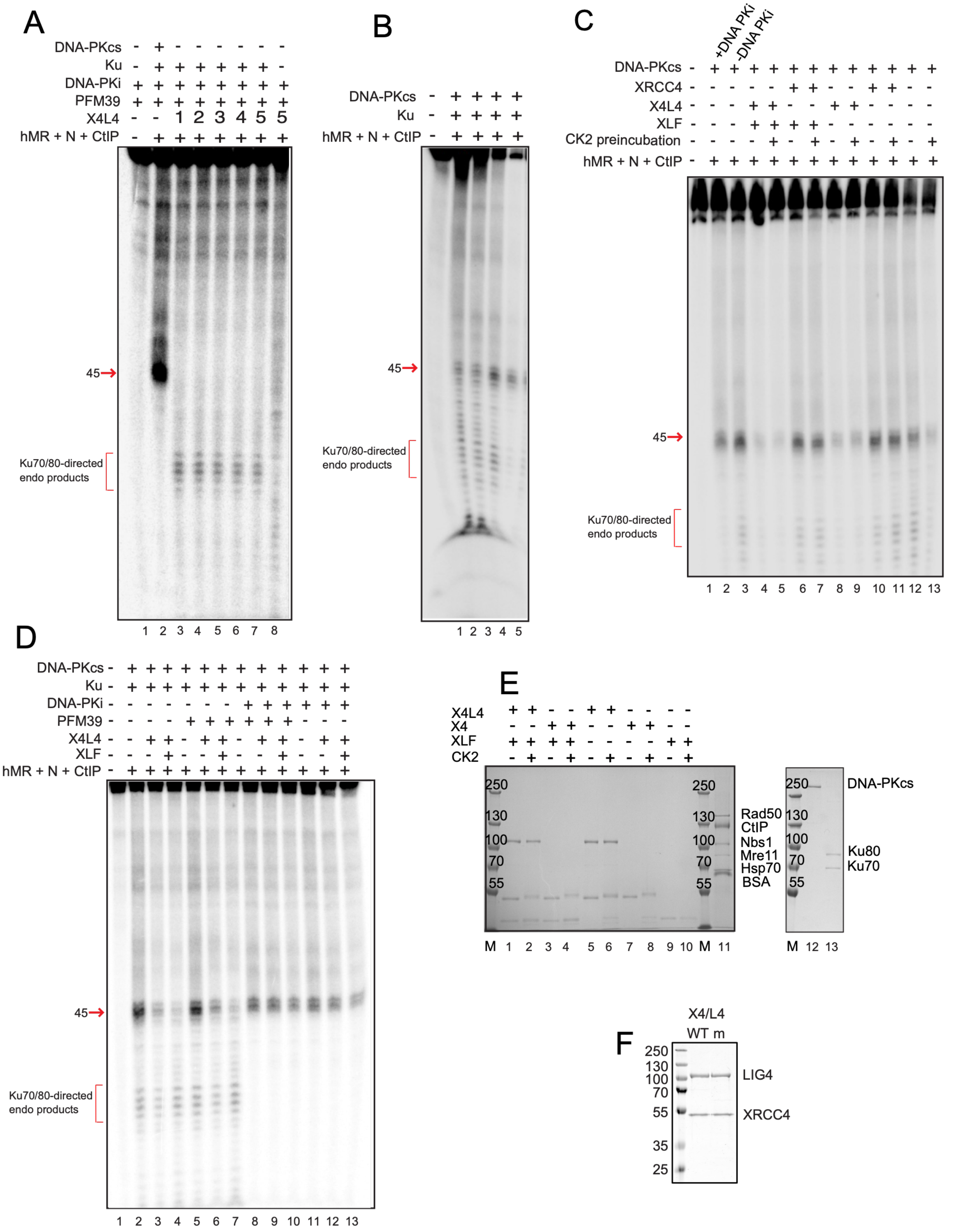

A
DNA-PKcs - + - - - - - -
Ku - + + + + + + -
DNA-PKi + + + + + + + +
PFM39 + + + + + + + +
X4L4 - - 1 2 3 4 5 5
hMR + N + CtIP - + + + + + + +
45
Ku70/80-directed endo products
1 2 3 4 5 6 7 8

B
DNA-PKcs - + + + +
Ku - + + + +
hMR + N + CtIP - + + + +
45
Ku70/80-directed endo products
1 2 3 4 5

C
+DNA PKi
-DNA PKi
DNA-PKcs - + + + + + + + + + + + +
XRCC4 - - - - - + + - - + + - -
X4L4 - - - + + - - + + - - - -
XLF - - - + + + + - - - - - -
CK2 preincubation - - - - + - + - + - + - +
hMR + N + CtIP - + + + + + + + + + + + +
45
Ku70/80-directed endo products
1 2 3 4 5 6 7 8 9 10 11 12 13

D
DNA-PKcs - + + + + + + + + + + + +
Ku - + + + + + + + + + + + +
DNA-PKi - - - - - - - + + + + + +
PFM39 - - - - + + + + + + - - -
X4L4 - - + + - + + - + + - + +
XLF - - - + - - + - - + - - +
hMR + N + CtIP - + + + + + + + + + + + +
45
Ku70/80-directed endo products
1 2 3 4 5 6 7 8 9 10 11 12 13

E
X4L4 + + - - + + - - - -
X4 - - + + - - + + - -
XLF + + + + - - - - + +
CK2 - + - + - + - + - +
250
130
100
70
55
250
130
100
70
55
Rad50
CtIP
Nbs1
Mre11
Hsp70
BSA
M 1 2 3 4 5 6 7 8 9 10 M 11
250
130
100
70
55
DNA-PKcs
Ku80
Ku70
M 12 13

F
X4/L4
WT m
250
130
100
70
55
35
25
LIG4
XRCC4

**Supplementary Figure 4. Effects of XRCC4/XLF/LIG4 on MRN endonuclease activity in vitro.** (A) Nuclease assays were performed with 35 nM MR, 35 nM Nbs1, 80 nM CtIP, 0.1 mM PFM39 and 0.25 mM NU7441 in reactions containing 10 nM Ku with or without 10 nM DNA-PKcs and either (1) 35 nM, (2) 70 nM, (3) 140 nM, or (4) 200 nM XRCC4/LIG4. (B) Nuclease assays were performed with 35 nM MR, 70 nM Nbs1, 80 nM CtIP and 10 nM DNA-PK with indicated concentrations of DNA substrate. (C) XRCC4, XRRC4/LIG4 and XLF were premixed as indicated, incubated with or without CK2 for 1 hour at $30^{o}C$ and added to nuclease assays at a final concentration of 40 nM. Nuclease assays were performed as (A) with 35 nM MR, 35 nM Nbs1, 80 nM CtIP,10 nM DNA-PK and 0.25 mM NU7441 or DMSO vehicle. (D) Nuclease assays were carried out as (A) with 35 nM MR, 35 nM Nbs1, 80 nM CtIP,10 nM DNA-PK and 35 nM XRCC4/LIG4 with or without 35 nM XLF (E) Nuclease assay performed as in (A) containing 35 nM MR, 35 nM Nbs1, 70 nM CtIP T847E&T859E,10 nM DNA-PK with a 100 nt substrate prepared as for the 197 nt substrate. Reactions in lanes 3-8 contained (1) 280 nM (2) 140 nM (3) 70 nM XRCC4 + XLF, and lanes 9-14 contained (4) 280 nM, (5) 140 nM, (6) 70 nM XRCC4/LIG4 + XLF.
